# Wnt Drives Clone Cooperation through Reciprocal Proportion Control

**DOI:** 10.64898/2026.12.23.776384

**Authors:** Vinay Ayyappan, Arjun Raj

## Abstract

Cell populations have an underlying clonal structure. Recent evidence shows that clonally-related cells share many distinct, heritable properties and that these heritable differences among clones are important for proper tissue development. These intrinsic differences in cells’ growth rates can lead to clonal competition, in which one population expands at the expense of another. However, it remains unknown whether self-organizing systems possess cooperative mechanisms that enable clones to compensate for growth rate differences. Here, we demonstrate that cooperative growth interactions can exist in self-organizing systems. Heritable differences in Wnt secretion and response among clones in gastruloids coordinate their growth, enabling initially unequal populations to converge toward similar abundances. We propose a mathematical model for “reciprocal proportion control” among clones in gastruloids. The key feature of this model is heritable differences among clones in their production of, and growth in response to, a signal such as Wnt. We directly measure Wnt secretion and responses in clonal stem cell populations and show that the reciprocal proportion control model quantitatively predicts the outcome of clone-clone interactions with minimal parameter fitting. Our model and mechanism suggest how developmental systems may have evolved ways to maintain clonal diversity.

## Introduction

Multicellular tissues develop from progenitor cells whose descendants form distinct clonal populations^1^. Increasingly, there is evidence that clones can have heritable individual phenotypic characteristics, and so their composition can shape the behavior of the population as a whole^2,3^. The dynamics of clonal populations determine which cells persist in developing tissues, what structures they contribute to, and in what proportions they are ultimately represented^2,4–6^. In many developmental systems, clonal abundance is thought to reflect intrinsic differences in growth rate, rather than interactions between clones^7,8^. Such growth behaviors have been observed in contexts like mouse intestinal growth^7^ and Drosophila testis development^9^. If all clones had equal growth rates, clone abundances would remain the same, producing neutral dynamics^10^. However, intrinsic growth rate differences can lead to some clones taking over the population, a classic example of competition.

However, clone abundance need not be determined solely by intrinsic differences in growth rate^11^. Rather, clone abundance may also be shaped by interactions between clones. The possibility of such interactions requires that clones have some intrinsic regulatory differences to enable communication across the clones in the population. Recent work describing heritable differences amongst clones^2,12,13^ admits the possibility of regulatory interactions between clones that could influence their growth. For instance, such interactions could lead to “winner take all” behavior, which nominally could look quite similar to the effects of intrinsic growth rate differences. Another intriguing possibility, however, is that of cooperative interactions, in which high abundance clones promote the growth of low abundance clones at their own expense. These cooperative growth dynamics could serve to maintain clonal diversity in a population^14–16^, and are not possible without some form of communication between clones.

What are the potential mechanisms by which such heritable differences could be sensed and acted upon to coordinate their growth? One possibility is that secreted signaling molecules allow cells to respond to the composition of their surrounding population. In bacteria, quorum sensing provides a well-characterized example of this principle, in which cells produce and respond to diffusible signals to coordinate population-level behaviors, including cooperative production of secreted factors^17–19^. Notably, quorum sensing relies upon individual cells having distinct responses to a common signal. Generally, in multicellular development, cells that are considered identical (such as clones in very early development) are thought not to have distinct regulatory properties, rendering such mechanisms implausible. However, the observation that there are heritable differences among stem cell populations in developing tissues^2,3,20^ admits the possibility that a common signal can guide growth interactions among clones. In particular, Wnt signaling is a compelling candidate for a mediator of growth interactions, given that it has been shown to suppress competitive interactions among cells in gastruloids^21^.

Here, we show that distinct mouse ES (mES) cell clones in gastruloids exhibit reciprocal control of their proportions during gastruloid development. Using a multicolor fluorescence-based clone-tracing system, we characterize growth interactions among pairs of mES cell clones, revealing the existence of cooperative growth during gastruloid development. We propose a mathematical model whereby intrinsic differences in Wnt signaling among clones enable them to coordinate their growth. We show experimentally that clones have heritable differences in how they produce and respond to Wnt, and these stable signaling properties quantitatively predict their growth interactions, including cooperative growth. From a dynamical systems perspective, these interactions can generate a stable attractor in clonal composition, such that populations initialized at different proportions converge toward a common equilibrium. Our findings reveal that clonal mES cell populations in gastruloids do not simply retain their intrinsic growth properties when assembled into a common tissue, but can instead adjust their growth in response to one another, providing one potential mechanism by which tissues coordinate population growth as they assemble.

## Results

### mES cell clones in gastruloids can exhibit compensatory growth

Characterizing interactions among clonal populations requires distinguishing intrinsic differences in clones’ growth from mechanisms that coordinate growth among clonal populations that undergo development together. Gastruloids offer a simplified setting in which heterogeneous populations must coordinate their growth to assemble a reproducible tissue structure^22^. Gastruloids begin as 3D aggregates of embryonic stem cells (ES cells) that break symmetry in response to a uniformly administered Wnt agonist, Chiron, and elongate^23–26^. Gastruloids develop from a starting population of defined size and composition that can be systematically manipulated, providing a tractable setting in which populations with distinct intrinsic properties can be brought together and their growth followed as they organize into a common tissue^2,27,28^. It is thus possible to ask whether, and how, the relative abundance of individual clonal populations influence each other’s growth as gastruloids develop.

To trace clones over the course of gastruloid development, we employed a strategy previously used in our lab^2^, whereby a polyclonal mouse embryonic stem (mES) cell population was transduced with plasmids encoding the fluorophores GFP, mKate2, and mOrange2 at high multiplicity of infection (MOI). Individual stem cells were then isolated and expanded into clonal lines, each carrying a unique fluorescent label (**Figure 1A**). We first asked whether the growth of clonal populations was affected by the presence or absence of other populations. If all clones grew at a similar rate within gastruloids, their final proportions would be determined by their proportions at the time of aggregation (**Figure 1B**). Clone proportions would be largely maintained throughout gastruloid development. We term this behavior “neutral growth.”

**Figure 1.**
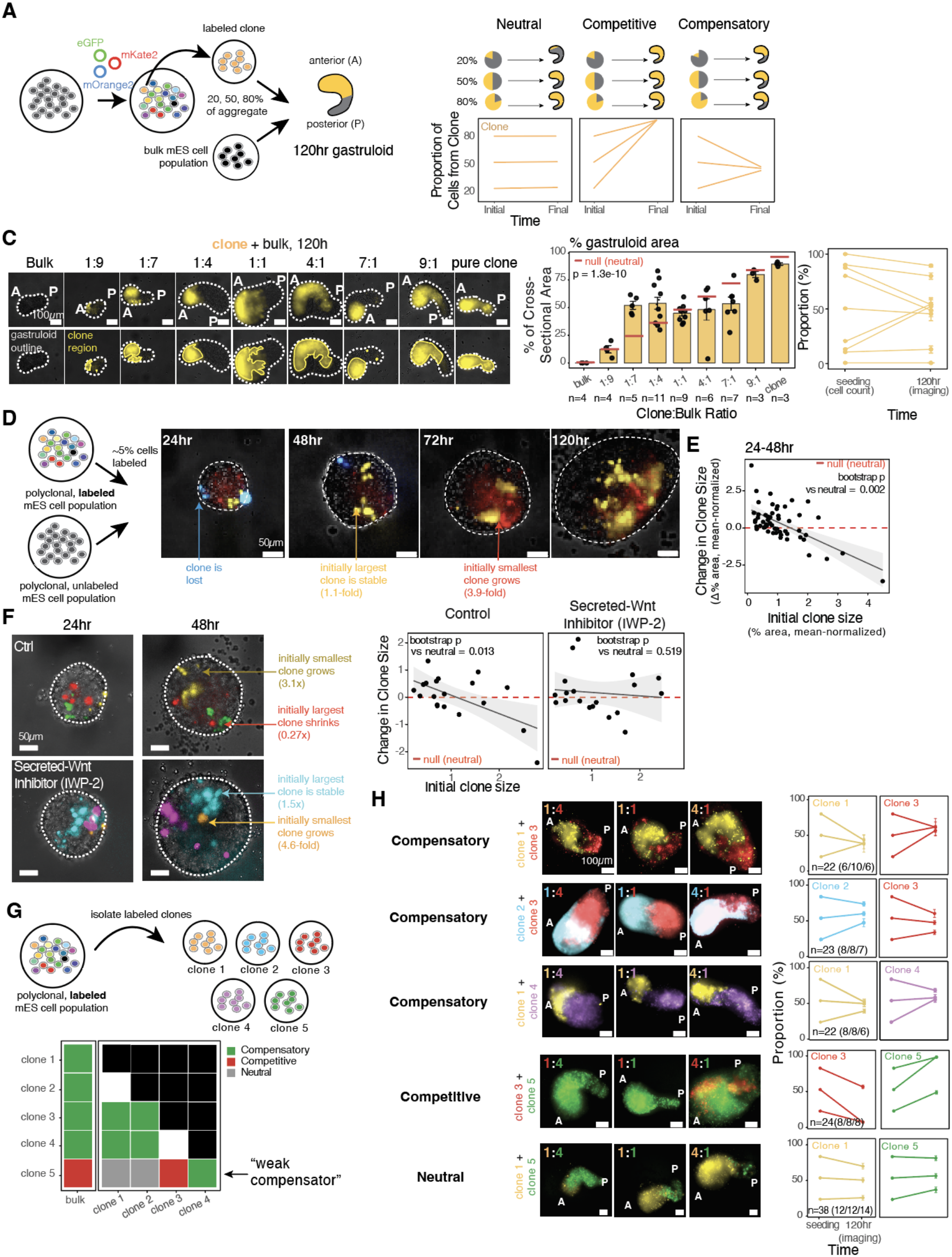
Mouse embryonic stem cell clones are capable of compensatory growth interactions in gastruloids. **(A)** Schematic describing the clone tracing strategy. A labeled stem cell clone was mixed alongside cells from an unlabeled bulk population of stem cells. Aggregates included 20%-80% of cells from the labeled clone. **(B)** Types of growth interactions. After gastruloid development, if the proportion of the gastruloid belonging to the labeled clone was preserved from the time of aggregation, the behavior was termed “neutral;” if the labeled clone grew to occupy the entire gastruloid, the behavior was termed “competitive;” and if the proportion of the gastruloid belonging to the clone converged upon some intermediate value across a range of initial proportions, the behavior was termed “compensatory.” **(C)** (*left*) Representative images of 120hr chimeric (labeled clone + unlabeled bulk) gastruloids aggregated at clone:bulk ratios of 1:9-9:1. Regions of the gastruloid segmented as belonging to the labeled clone are annotated, as is the gastruloid outline. *(right)* Bargraph showing the percentage of gastruloid cross-sectional area occupied by the labeled clone across clone:bulk ratios. Red lines correspond to the expected percentage-area under a neutral (interaction-free model) where final clone proportions track their initial proportions. An additional representation of this data as a linegraph comparing initial clone:bulk ratios at the time of aggregation with clone size (proportion of gastruloid area) at 120hr after aggregation is also shown. **(D)** Representative images of polyclonal gastruloids where ∼5% of cells are labeled. At this frequency, each color is assumed to correspond to a clone. **(E)** Scatterplot comparing initial clone size at 24hr (percentage of gastruloid cross-sectional area) and change in clone size over 24-48hr. A solid black line represents a linear fit to the experimental data. A red dashed line is drawn to correspond to the neutral null predicted relationship between initial size and 24-hour difference in size. **(F)** Comparison of initial (24hr) clone size vs. change in clone size over 24-48hr in polyclonal gastruloids under control and Wnt-inhibited (4µM IWP-2) conditions. Representative images are shown, as are scatterplots. A solid black line represents a linear fit to the experimental data. A red dashed line is drawn to represent the neutral null prediction. **(G)** Grid depicting growth interactions among pairs of experimentally-derived clones. **(H)** Examples of clone pairs demonstrating compensatory, competitive, or neutral behavior. Representative images are shown (clone:clone ratios of 1:4, 1:1, and 4:1 from left to right), as are lineplots comparing clone proportions at the time of aggregation versus at 120hr.

Another potential pattern of clone behavior is one where one clone consistently grows faster than other clones. We term this behavior “competitive growth.” Competitive growth could be observed in the absence of clone-clone interaction, due to differences in intrinsic growth rates that cause the relative proportions of clones to change over time, with faster growing clones increasing in abundance. Competitive growth could also be observed in the setting of interactions that allow one clone to grow at the expense of another.

A third type of clone growth behavior is “compensatory growth” that counteracts differences in initial abundance. Compensatory growth requires the existence of clone-clone interactions. For example, if a clone is initially not abundant, its growth may be promoted by other clones, enabling it to “catch up” in abundance. On the other hand, if a clone is initially over-abundant, its growth may slow down while other, less-abundant clones are promoted. In this case, gastruloids seeded with different initial proportions of a given clone would be expected to converge toward a common final proportion, regardless of the initial fraction of that clone within the aggregate.

To distinguish between neutral, competitive, and compensatory behavior among clones, we made chimeric gastruloids comprising a fluorescently-labeled clone and an unlabeled bulk population at ratios ranging from 1:9 (clone:bulk) to 9:1 and imaged these gastruloids after 120hr of development, measuring the proportion of gastruloid cross-sectional area occupied by labeled cells (**Figure 1C**). Neutral growth behavior would result in the final fraction of cells in each gastruloid belonging to the labeled clone closely reflecting its initial composition. However, we observed that, for clone:bulk ratios between 1:7 and 7:1, the fraction of gastruloids occupied by labeled cells converged toward a common proportion (∼50%), a statistically significant departure from the neutral null model (p=1.3e-10) and suggesting that clones in gastruloids can display compensatory growth. Plotting each clone:bulk ratio as a line connecting its initial proportion to its measured proportion at 120 hours shows this behavior directly; lines beginning between 10% and 90% of the aggregate converge on ∼50%. We corroborated our findings using flow cytometry, and in additional, independently-isolated clones (**Extended Data Figure 1A-C, Extended Data Figure 2, Extended Data Figure 3**). Across two experimental batches, 7/9 clones demonstrated compensatory growth when paired with a bulk mES cell population. Our findings thus indicated that mES cell clones are capable of compensatory growth.

We wanted to confirm that varying the initial clone ratio was still able to maintain normal gastruloid patterning. Therefore, we immunostained for T/Brachyury (T), a marker of posterior cells in chimeric gastruloids aggregated at clone:bulk ratios from 1:9 to 9:1. Across the range of initial clone-bulk ratios over which we observed compensation (1:7-7:1) the T-expressing proportion of the gastruloid remained the same (**Extended Data Figure 1D-E**). Compensatory growth can thus occur without a detectable disruption to gastruloids’ polarization of T and the size of their T-expressing domain. This robustness could reflect a role for compensatory growth in preserving cell-fate composition, or independent regulation of clonal proportions and cell-fate composition.

The experiments above used defined combinations of clonal and bulk mES cell lines seeded at controlled ratios to test whether individual clones could demonstrate compensatory growth with a bulk population. In these experiments, labeled clones were initially present in a much higher proportion than would be observed within a bulk population; thus we sought to test whether we could observe similar behavior when clones were present in a more natural abundances within the population. As before, if clones are capable of compensatory growth, we would expect that, in a bulk population, differences in clone size would diminish over the course of gastruloid development: initially-large clones would grow more slowly, while initially-small clones would grow more quickly. We therefore asked whether clone sizes measured later in development were less divergent from one another than expected based on their initial sizes. We mixed a fluorescently labeled polyclonal population with an unlabeled bulk population such that 5% of cells in the final mixture were labeled. Per the above fluorescent labeling approach, each fluorescent label could be used to identify an individual clone. We then imaged gastruloids at 24-hour intervals over 120 hours of development. We observed that clone growth between 24 and 48 hours was negatively associated with initial clone size, deviating from the flat relationship expected under a null model of proportional growth (**Figure 1D–E, Extended Data Figure 4A-B**). Thus, larger clones tended to grow less than smaller clones during this interval, consistent with early compensatory growth. Differences in clone size established early in gastruloid development were subsequently reduced, consistent with compensatory growth arising early during gastruloid development.

To confirm that compensation is already underway at stages earlier than the 120 hour endpoint tested above, we generated chimeric gastruloids comprising a labeled clone and an unlabeled bulk population at initial ratios of 1:4 or 1:1. We imaged gastruloids at 24 and 48 hours after aggregation (**Extended Data Figure 2C-D**). For two of the three clones evaluated, the labeled population increased in size, with greater growth when the clone comprised 20% of the initial aggregate than when it comprised 50%. The third clone decreased in size, with a greater decrease when the clone comprised 50% rather than 20% of the initial aggregate. Notably, compensatory behavior was evident prior to the activation of Wnt signaling by Chiron per the gastruloid protocol, suggesting that interactions between clones can be initiated before this exogenous developmental cue is introduced. Our results suggested that compensatory growth can occur within the first 48 hours of gastruloid development.

We wanted to test whether clone sizes were a result of their interactions or some general regression of clone size towards the mean. To test whether an interaction of some kind was responsible for the behavior, we tested whether inhibiting Wnt secretion altered the early dynamics of clone growth. We focused on Wnt signaling because it (and in particular, secreted Wnt signaling^24^) is required for proper gastruloid development^21^, and is exogenously activated across the cell population as part of the gastruloid protocol. Moreover, it is known that cells in gastruloids exhibit heterogeneity in Wnt pathway activity even prior to the administration of Chiron^2,27,29^. We measured relative clone proportions as above, mixing fluorescently labeled cells with unlabeled cells such that 5% of the initial population was labeled. We compared these measurements for untreated gastruloids and for gastruloids treated from 0-48 hours with an inhibitor of Wnt secretion, IWP-2. In untreated gastruloids, the relationship between change in clone size from 24 to 48 hours and initial clone size was inverted, a signature of compensation; the deviation from the flat relationship predicted by a neutral null model was statistically significant (p=0.013). Larger clones tended to grow less than smaller clones over this interval, consistent with the early compensatory growth observed above (**Figure 1F**, **Extended Data Figure 4C–F**). In contrast, IWP-2 treatment weakened the relationship between clone size and clone growth (p=0.022 versus control). Under IWP-2 treatment, change in clone size was no longer significantly associated with initial clone size (p=0.519). The data modestly favored no association between change in clone size and initial clone size (Bayes factor BF_01_ = 3.2 in favor of the null). Of note, if IWP-2 disrupted compensatory growth simply by reducing overall Wnt pathway activation, downstream activation with Chiron might restore compensatory growth. However, if compensatory growth requires signaling between clones through secreted Wnt ligands, downstream activation would not necessarily restore these interactions. When we administered the Wnt agonist Chiron from 48-72hr, we could not rescue compensatory growth in gastruloids treated with IWP-2 (**Extended Data Figure 4G-H**). Taken together, our data indicated that the observed compensatory growth depended at least partly on secreted Wnt signaling.

Clones in a polyclonal gastruloid appear broadly capable of compensatory growth, a pattern that reflects many pairwise interactions at once. We wanted to test whether all clone pairs consistently exhibited compensatory growth or whether some pairs instead maintained their initial proportions or displayed competitive behavior. We isolated 5 fluorescently-labeled clones and characterized the ability of each clonal population to compensate with a bulk population and with each of the other clones (**Figure 1G**, **Extended Data Figure 5**). Four of these five clones exhibited compensatory growth when aggregated alongside a bulk population. Of the 8 clone-clone pairs tested (two pairs could not be evaluated since they shared fluorophores, making it hard to confidently segment each clone), 5 pairs demonstrated compensatory growth, while two pairs exhibited neutral behavior, and one pair produced competitive behavior. These growth behaviors were consistent across experimental replicates, suggesting that the outcome reflects properties of the specific clone pairing rather than experimental variability. One clone (clone 5) tended to be a “poor compensator,” capable of demonstrating compensatory behavior in one pairing (clone 4) and rather tending to compete or exhibit neutral behavior when paired with bulk and 3 of the 4 other clones. All neutral and competitive pairings involved this clone (**Figure 1G-H**, **Extended Data Figure 5**). We further confirmed our findings by subsequently isolating an additional, independent batch of four clones, identifying compensatory growth in clone-clone and clone-bulk chimeric gastruloids generated from this additional batch of clones (**Extended Data Figure 6**). Across both experimental batches, 7/13 clone pairs demonstrated compensatory growth. Thus, a given clone can exhibit compensatory, neutral, or competitive growth depending on its partner.

One potential reason that clones could exhibit differential growth rates is our previous demonstration that clones have fate biases^2,3^. Thus, it could be that a clone that always adopts, say, a posterior fate may proliferate faster simply due to the cell types it adopts rather than any inherent differences in proliferative capacity^30^. To test this possibility, we compared compensatory behavior in clone 2, finding that it exhibited compensatory growth both when it contributed primarily to anterior fates in one pairing (with clone 3) and when it contributed primarily to posterior fates in another pairing (clone 4) (**Extended Data Figure 5D**). This result argues against the possibility that apparent compensation arises due to clones differentiating into cell types that grow faster or slower, rather indicating that compensatory growth must arise from clone-clone interactions.

### A minimal model of reciprocal proportion control captures cooperative growth interactions among mES cell clones

Our experimental observations demonstrated the existence of collective control of clone growth within gastruloids. From a dynamical systems perspective, for populations where clone proportions tend toward a consistent proportion, there appears to be some balanced attractor state featuring some characteristic ratio among cooperating clones. In such systems, different subpopulations must have some distinguishing characteristic, such as a signaling molecule unique to each subpopulation. This principle is illustrated by bacterial quorum sensing, where variation in both secreted signals and their receptors among different bacterial strains can allow groups of bacterial strains to specifically recognize one another and cooperatively coordinate behaviors like swarming^31,32^. Thus, cooperative interactions cannot arise between equivalent populations, because if two clones produced and responded to signals identically, neither could grow preferentially when less abundant in response to a global signal.

In the case of developmental biology, it is more challenging to envision such mechanisms because clones descended from one parental line are generally thought to be equivalent, differing at most in their intrinsic growth rates. While in some systems distinct cell types can communicate through dedicated ligand–receptor pairs, it is unlikely that clones would rely on such a mechanism because doing so would require each clone to produce distinct signals that identify their origin. Therefore, any plausible mechanism that corrects differences in abundance must instead work via a signal every clone makes and every clone receives, with clones differing only in how much they make and how strongly they respond. We thus asked whether compensatory growth could emerge from a simple signaling circuit in which clone proportions could be controlled by a single growth signal.

We developed a “reciprocal proportion control” model whereby clones could exhibit control of each other’s growth through heritable differences in their production and response to a common growth signal (**Figure 2A-C**). Per this minimal model, each clone in a population produces some characteristic amount of a growth signal (S). At the same time, each clone’s growth rate is a non-monotonic function of the level of that same signal. In our model, each clone has a signal level that maximizes its growth (θ_c_), as well as a characteristic “response width” to signal (w_c_), i.e. some clones require more signal to grow than others, and some clones have high growth over a wider signal range than others (**Figure 2B**). Since each clone produces the signal at some rate of signal production (σ_c_), the total signal concentration within a gastruloid is the sum of the signal production of each clone weighted by the relative abundance of those clones. Thus, a gastruloid made purely of one clone will produce signal at that clone’s own signal production level, while the signal level in a gastruloid that is the mixture of two clones will sit at an intermediate position set weighted by the ratio between clones. Potentially, then, a particular ratio of clones could generate a signal concentration such that the two clones grow at the same rate (a fixed point), which would mean that the relative proportions of the clones does not change. The question then becomes whether this fixed point is stable, meaning that the system will naturally push itself towards this fixed point, resulting in stable proportions of clones.

**Figure 2.**
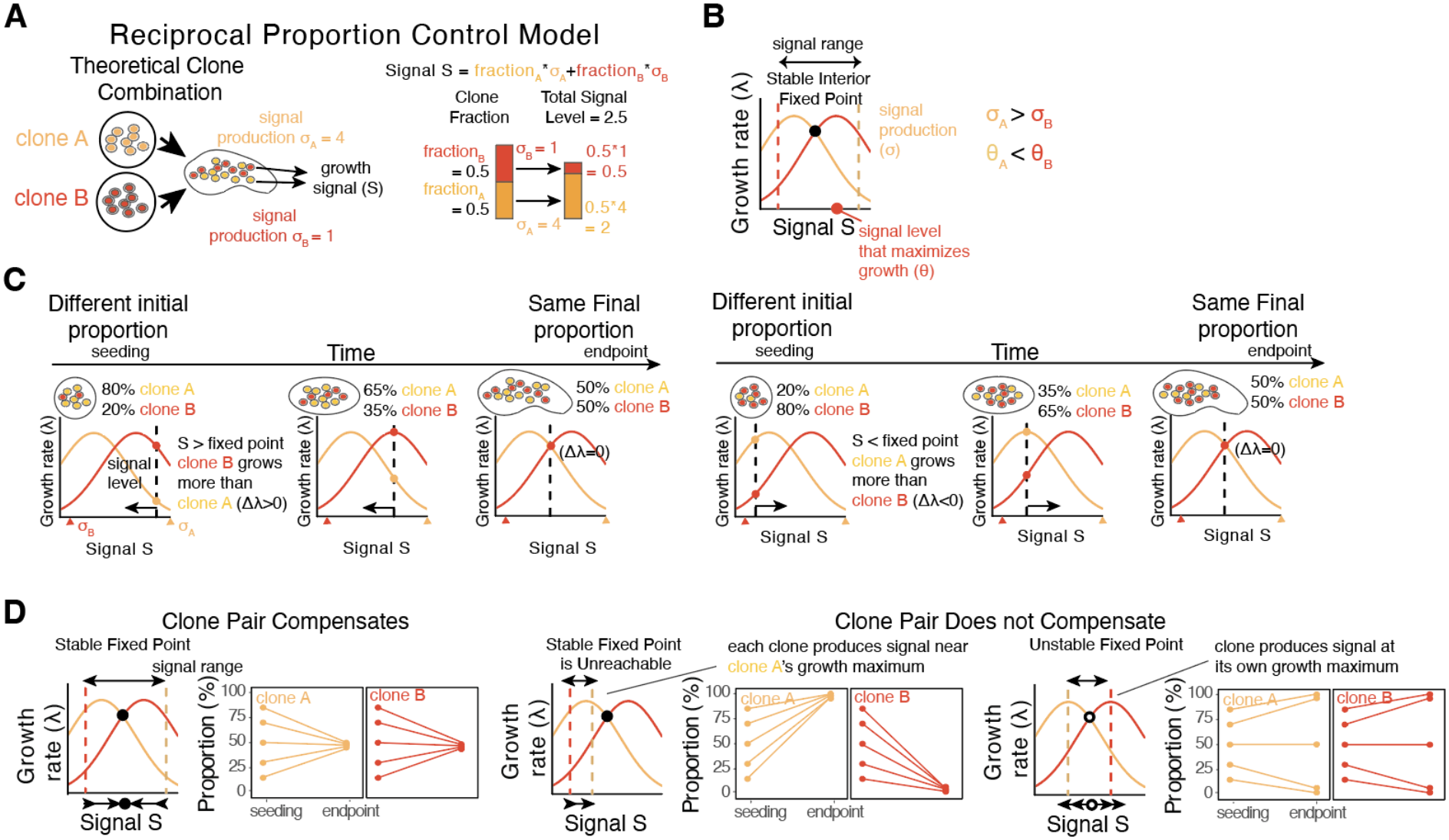
A mathematical model of reciprocal proportion control explains compensatory growth interactions. **(A)** Schematic describing the reciprocal proportion control model. Each clone produces a growth signal at a characteristic rate. The total signal level within the gastruloid is therefore the sum across clones of each clone’s fraction within the aggregate, multiplied by its signal production rate. **(B)** Schematic depicting the relationship between each clone’s signal production and growth in response to signal. The signal level within a gastruloid always lies between the signal levels of a hypothetical gastruloid comprised purely of either one clone. Each clone has a non-monotonic growth versus signal relationship, with a characteristic signal level that maximizes its growth. When some ratio between clones produces a signal level where the clones have equivalent growth rates, a stable attractor is achieved, and compensatory growth is possible. **(C)** Schematic describing the time course of compensatory growth. Clones are initially present within a gastruloid at unequal proportions. If the majority clone’s signal production rate is such that the overall level of signal in the gastruloid favors the minority clone’s growth, the latter is able to grow faster to “catch up” to the more abundant clone. **(D)** Schematic describing signal production values and signal responses for which compensatory growth can be achieved and for which other growth interactions result. Compensatory, competitive, and “winner takes all” behavior are examples of behavior produced by the model.

The reciprocal proportion control model is a configuration of these parameters that results in the fixed point being stable (**Figure 2C**), allowing for compensatory growth of clones and maintenance of clonal diversity without requiring exotic multi-species or multi-pathway interactions^33,34^. The key requirement for the fixed point to be stable is that the clone that grows best at lower signal levels (more responsive; Clone A) produces more signal, while the clone that grows best at higher signal levels (less responsive; Clone B) produces less signal (**Figure 2D, Extended Data Figure 7**). At the fixed point, the two clones grow at the same rate. Consider the case where the clone with the lower signal production but higher response level increases its proportion slightly (Clone B). In that case, the overall proportion of Clone B would increase, causing the overall signal level to decrease due to the weighting; thus, the system would reduce the growth of Clone B in favor of Clone A, restoring the balance between the clones. Correspondingly, an increase in Clone A would lead to higher levels of signal, thus increasing the amount of Clone B and again restoring the balance between clones’ proportions. (**Supplementary Movie 1**).

By contrast, if each clone produced a signal level close to its own preferred signal level, the same fixed point could now become *unstable*. As before, at the fixed point, the clones grow at the same rate, but now, it would not maintain those proportions upon deviations. If we take the case where Clone A’s proportion increases slightly, the overall level of signal in the system would also increase slightly. An increase in signal would continue to favor the growth of Clone A over Clone B, amplifying the difference in abundance between Clone A and Clone B. Thus, as the proportion of either clone increases, the overall signal level shifts toward the level that maximizes that clone’s growth, further increasing its growth advantage (“winner takes all”). Movies depicting outcomes when varying each model parameter, including sweeps of signal production, signal response curve height, width, and peak location are shown as **Supplementary Movies 2-7**.

Another scenario is the situation where both clones produced a low level of signal, in which case the level of signal within the aggregate might never approach that needed for a fixed point to emerge. In this scenario, the entire range of possible signal levels within the aggregate would be predicted to favor the more responsive clone, enabling it to take over the system, producing behavior resembling “competitive growth”.

Notably, compensatory behavior could be captured without modeling localized signaling interactions. We therefore built an agent based model to test cases where the growth signal was mixed throughout the gastruloid or if the signaling range were limited, and therefore dependent upon local spatial effects (**Supplementary Movie 7**). Since this version of the model considered the signaling environment within some neighborhood around each cell, we could systematically test whether compensatory growth could be achieved at different neighborhood sizes (**Extended Data Figure 8**). Simulations could produce compensatory growth whether signaling was global (i.e., throughout the gastruloid) or restricted to an immediate, one-cell radius. Since a spatial component did not appear to be necessary to our model, we considered our minimal model using a system of ODEs sufficient to qualitatively capture reciprocal proportion control.

A prediction of our reciprocal proportion control model is that mixtures of compensating clones can form larger gastruloids than either clone alone, even when the clones differ in their intrinsic growth rates. Compensatory growth occurs when the clone that grows best at lower signal levels produces more signal, while the clone that grows best at higher signal levels produces less. Each clone alone therefore generates a signal level that is not optimal for its own growth. Mixing the clones brings the signal level between those produced by either clone alone, allowing the population to grow better overall. Indeed, we observed that in chimeric gastruloids exhibiting compensatory growth, the largest gastruloids were those formed from a 1:1 ratio of clones (**Extended Data Figure 1D**). Thus, reciprocal proportion control predicts how gastruloid size and clone proportions can be independent from clones’ intrinsic growth rates.

### Clones differ in their response to and production of Wnt

Our model of reciprocal proportion control relies on a signal that exerts a non-monotonic effect on cell growth. Many signaling pathways can, in principle, exert a strong effect on stem cell growth, including growth factor signaling^35,36^, Notch signaling^37–39^, and BMP signaling^40^. Wnt ligands in particular, have been noted to produce non-monotonic responses in stem cells^41^, and Wnt has an established role in cell proliferation^42^. We sought to test whether activation or inhibition of different signaling pathways produced non-monotonic effects on gastruloid size. To do so, we treated gastruloids made from a bulk population of mES cells with activators and inhibitors of Wnt, Fgf, BMP, and Notch signaling from 0-48 hours of development. While perturbations to Fgf, BMP, and Notch signaling pathways had no clear effect on gastruloid size, activation and inhibition of Wnt signaling resulted in dose-dependent decreases in gastruloid size at 120 hours (**Figure 3A**). The Wnt agonist Chiron (Chr) had a non-monotonic effect on gastruloid size at 120 hours, as did recombinant mouse Wnt3a (**Figure 3A-B**); in bulk gastruloids, 0.5-3µM Chr produced the largest gastruloids. Gastruloids from our clonal mES cell lines appeared to have a unique “optimal dose” of Chiron for each line, with some of the least responsive clones tested having the largest gastruloids at >10µM Chr (**Figure 3B**, **Extended Data Figure 9**).

**Figure 3.**
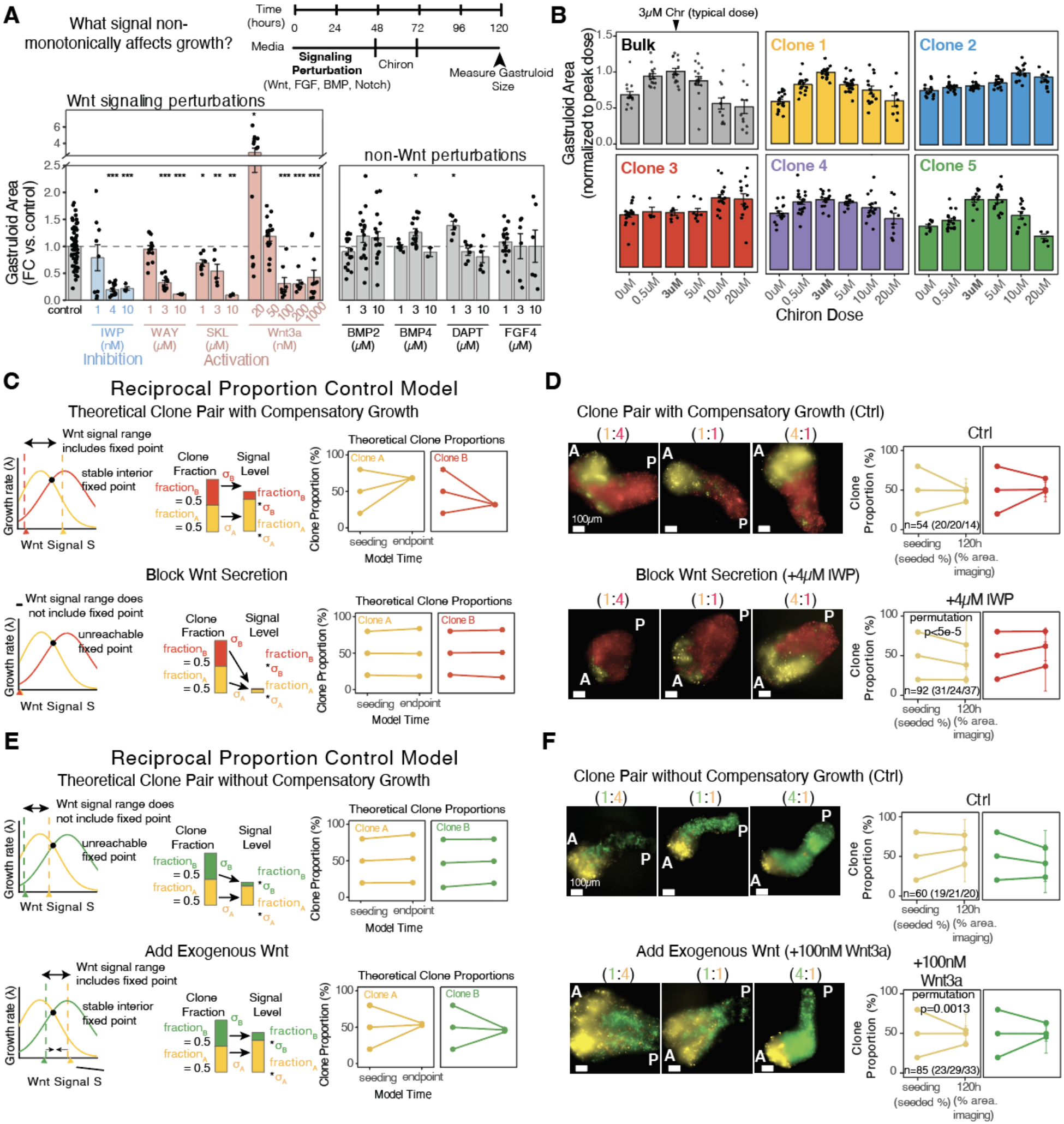
Wnt signaling can coordinate compensatory growth in gastruloids. **(A)** Signaling perturbations were applied to Wnt, Fgf, BMP, and Notch signaling over 0-48hr of gastruloid development. A bargraph is shown depicting gastruloid size at 120hr under different signaling perturbations. Bars are colored according to whether they represent Wnt inhibition, Wnt activation, or a non-Wnt-related perturbation. Asterisks (*) correspond to p<0.05, **p<0.01, ***p<0.005. **(B)** Bargraphs showing gastruloid size for gastruloids made from bulk mouse embryonic stem (mES) cells or clonal mES cell lines at 120hr under different doses of Chiron. The standard 3µM Chiron dose is denoted with a black carrot. **(C)** Schematic describing predicted behavior of chimeric gastruloids under control conditions and when Wnt secretion is inhibited. For clone pairs that demonstrate compensatory growth, blocking Wnt secretion is predicted to lower the signaling range such that a stable fixed point is not achievable. **(D)** Wnt inhibition (IWP-2 treatment) in a clone pair that demonstrates compensatory growth. Representative images and line graphs are shown. Data represent a total of 54 (control) and 92 (IWP) gastruloids across two independent experiments. **(E)** Schematic describing predicted behavior of chimeric gastruloids under control conditions and when exogenous Wnt is administered. For clone pairs that do not demonstrate compensatory growth because their signaling range is too low for a stable fixed point to be achieved, adding Wnt is predicted to raise the signaling range such that a stable fixed point is now achievable. **(F)** Exogenous Wnt3a treatment in a clone pair that does not demonstrate compensatory growth. Representative images and line graphs are shown. Data represent a total of 60 (control) and 85 (Wnt3a) gastruloids across two independent experiments.

In testing Wnt’s role in coordinating growth, we sought to distinguish effects on growth from broader effects on development. If perturbing a signaling pathway changes gastruloid size by disrupting differentiation or axis formation, the size change may be an indirect consequence of altered development rather than a direct effect on growth. In bulk gastruloids, we used mES cells harboring a a fluorescent reporter for T (Brachyury::GFP^43^) and confirmed that large gastruloids at 0.5µM Chiron and small gastruloids at 5-20µM Chiron could still elongate and could still have polarized expression of T (**Extended Data Figure 10**), suggesting Chiron dose has an effect on size while not disturbing other morphological and molecular characteristics of the gastruloids. Wnt thus appeared to be a strong candidate signaling pathway for coordinating compensatory growth.

Another critical element of the reciprocal proportion control model is that individual clones should differ in how much Wnt they produce. We performed ELISA on lysates from gastruloids made from five clonal lines, which revealed that clones produced different levels of Wnt3a. Bulk RNA-seq showed a corresponding spread in total Wnt ligand expression (Wnt3+Wnt3a+Wnt8a+Wnt8b) (**Extended Data Figure 11)**. Clones derived from a single parental population therefore produce different amounts of Wnt and grow best at different levels of Wnt activation.

### Wnt signaling can coordinate compensatory growth among mES cell clones

We wanted to test whether secreted Wnt signaling^44^ is necessary for compensatory growth behavior in mES cell clone pairs. A prediction of the reciprocal proportion control model is that if Wnt secretion were blocked in a gastruloid comprising a pair of clones, compensatory growth would be lost. Such a scenario would mean that, no matter the initial ratio between clones in a pair, the signal level would be in a regime where one clone’s growth rate is greater than that of the other (and therefore, an initially less abundant clone could never “catch up”) and no clone-clone ratio would be capable of producing a stable fixed point (**Figure 3C**, **Extended Data Figure 12**). We used 4µM IWP-2 (IWP) to block Wnt secretion in gastruloids made from a pair of clones (clone 1 and clone 3) that displayed compensatory growth under unperturbed conditions. IWP treatment disrupted compensatory growth in gastruloids (p<0.00005), resulting in neutral behavior (**Figure 3D**). IWP treated gastruloids still had an elongated morphology, but unlike control conditions, clone sizes at 120 hours closely reflected their initial seeding proportions (i.e., when clone 1 began as 20% of an IWP-treated gastruloid, it occupied a correspondingly small fraction of the cross sectional area of that gastruloid at 120hr, whereas under control conditions, the clone grew to occupy ∼50% of the gastruloid’s cross-sectional area). We similarly treated gastruloids comprising a clone and bulk with IWP-2, again resulting in a loss of compensatory growth for the two clones (clone 1, clone 3) evaluated (p<0.00005 for each clone) (**Extended Data Figure 13A**). By contrast, when we treated these clone-bulk pairs with inhibitors of Notch signaling (10µM DAPT) or Nodal signaling (5µM SB-431542), we did not see significant differences in growth behavior (**Extended Data Figure 13D-E**), with chemically-treated and control gastruloids similarly showing the convergence of clone proportions characteristic of compensatory growth.

Having demonstrated that secreted Wnt signaling is necessary for compensatory growth for at least some clone pairs, we wondered whether clone pairs that typically do not demonstrate compensatory growth could be made to compensate with the addition of Wnt ligand. In the reciprocal proportion control model, if the range of total signal produced by a clone pair is too low, then a stable fixed point is unreachable by that clone pair, resulting in competitive or neutral behavior (**Figure 3E**, **Extended Data Figure 12**). For compensatory growth to occur, the range of signal levels produced by the aggregate must include a level at which both clones grow at the same rate. At lower signal levels, one clone should grow faster, while at higher levels, the other should grow faster, so that whichever clone is less abundant gains a growth advantage. In principle, raising the overall baseline signal level such that the new range of signal levels includes a level at which both clones grow at the same rate should rescue cooperative behavior by the clone pair (i.e., create a stable fixed point). One potential way to increase the overall range of signal within a gastruloid is treatment with exogenous Wnt ligand. We made gastruloids from a pair of clones (clone 1, clone 5) that, under control conditions, exhibited neutral behavior and treated these gastruloids with 100nM Wnt3a. Clones in these gastruloids treated with Wnt3a were now capable of compensatory growth (p=0.0013) (**Figure 3F**). Furthermore, when we took a clone that did not compensate with bulk mES cells under control conditions (clone 5), exogenous Wnt3a was again sufficient to rescue compensatory growth (p=0.0003), and a second pairing of clones (clone 3, clone 5) that did not compensate under control conditions could also be rescued by Wnt3a (p<0.00005, **Extended Data Figure 13B-C**).

### Measured properties of mES cell clones predict their growth interactions

Having observed examples of compensatory, competitive, and neutral behavior among clone pairs (**Figure 1G-H**) and having identified the ability of Wnt signaling to coordinate growth interactions among clone pairs (**Figure 3**), we wanted to determine whether clones’ measured Wnt production and responses quantitatively predicted their behavior in clone-clone chimeric gastruloids (**Extended Data Figure 14A-B**). Our ODE model of reciprocal proportion control takes three parameters for each clone: a rate of signal production (`σ`) as well as a characteristic signal level that maximizes clone growth (`θ`) and a response width (`w`). We measured signal production using our ELISA, as described above. We obtained the signal level that maximizes clone growth and each clone’s response width from our Chiron dose-response measurements described above. (**Figure 4B**). Our measurements were taken in units of Wnt3a per cell and µM of Chiron, respectively. We therefore needed three global constants to put our measurements on a common signal axis. Two were applied to our ELISA measurements: `K` converts a clone’s Wnt3a per cell into signal concentration within the aggregate, and `c` sets where the average clone sits on that axis, together giving `σ` = `c` + `K`·(measured Wnt3a per cell). The third, `α`, is a dimensionless parameter scaling every clone’s measured response width. We chose values for the three by minimizing error across measured clone proportions in 8 clone pairs. Because they are global, applied identically to every clone, they set the units of the signal axis but cannot change which clone produces more Wnt or which grows best at a higher signal level, i.e. no clone pair was parametrized differently than another (**Figure 4C**).

**Figure 4.**
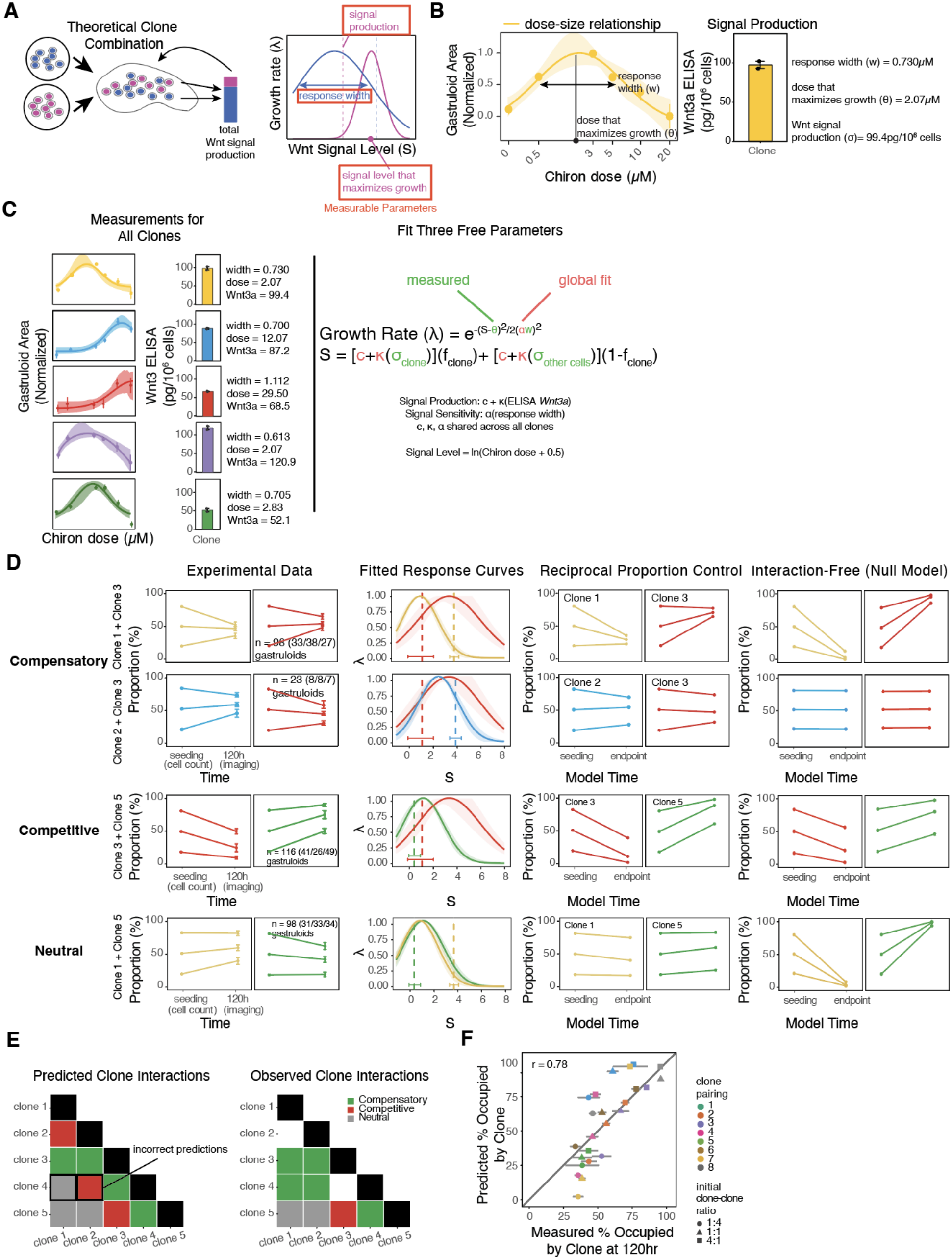
Clones’ measured Wnt signaling characteristics quantitatively predict their growth interactions. **(A)** Schematic depicting model components that can be measured. **(B)** Measured relationship between gastruloid size and Chiron dose for one clone, as well as its ELISA-measured Wnt3a level. Extraction of model parameters of Wnt signal production (`σ`), signal level that maximizes dose (`θ`), and response width (`w`) is also shown. **(C)** Diagram depicting extraction of model parameters and scaling across all clones. **(D)** Representative examples of fitted signal level vs. growth curves, as well as predicted growth interactions and experimentally measured growth behaviors. For comparison, interaction-free behavior, where clone proportions over time are predicted based upon their intrinsic growth rates, are shown. Examples are shown for compensatory, competitive, and neutral behavior. **(E)** Predicted classes of clone-clone behavior and observed classes of clone-clone behavior for 10 clone pairs. Two boxes are left blank in the right grid because two clone pairs included clones sharing a fluorescent label, making segmentation not possible. **(F)** Scatterplot of measured versus predicted clone size at 120hr (i.e., % of gastruloid area occupied by one clone in a pair). Each color corresponds to one clone pair, and the shape of the points corresponds to the initial clone-clone ratio.

Our model with fitted parameters for each clone was largely able to recover the observed changes in fractions of individual clone pairs in chimeric gastruloids (**Figure 4D**, **Extended Data Figure 14D**). For example, in the pairing of clone 1 and clone 3, each clone’s intrinsic growth rate (based upon the size of gastruloids made from each pure clone) would predict that one clone (clone 3) would grow more quickly and take over the gastruloid. However, the reciprocal proportion control model predicted that the clones would display compensatory growth, with each clone’s proportion in chimeric gastruloids ∼50% regardless of the initial ratio in which the clones were aggregated.

Similarly, in the pairing of clone 2 and clone 3, which have similar intrinsic growth rates, a naïve prediction would be that if the clones were initially mixed in different ratios, their proportions at the time of aggregation would remain preserved across gastruloid development. By contrast, the reciprocal proportion control model predicted this pair of clones to display compensatory growth. In each of these cases, the behavior predicted by the reciprocal proportion control model was borne out experimentally, with both clone pairs demonstrating compensatory growth.

A possibility that our model could address is that some clones may be poor compensators because their signal production limits the range accessible to the pair. Consistent with this idea, clone 5, which exhibited non-compensatory behavior with most of the clones tested, had the lowest Wnt3a protein levels by ELISA (and further supporting this finding, the lowest total Wnt RNA expression of any clone tested). Of note, clone 5 also expressed lower levels of ligands in the Nodal, Fgf, and Notch pathways (**Extended Data Figure 15**), so reduced Wnt production may be one of several differences contributing to its behavior. Indeed, in the pairing of clone 1 and clone 5, the reciprocal proportion control model, on the other hand, predicted neutral behavior in which the clones’ proportions at the time of aggregation would remain preserved across gastruloid development.

Overall, when we classified the predicted clone-clone interactions as “compensatory,” “competitive,” or “neutral,” our model with measured parameters matched experimental observations for 6/8 clone pairs (**Figure 4E**). Across all 8 clone pairs and 3 initial ratios (24 data points), predicted and measured clone proportions were strongly correlated (r=0.78) (**Figure 4F**). The model tended to underpredict compensatory interactions, incorrectly classifying two experimentally compensating clone pairs as competitive or neutral. One possible explanation is the assumed functional form of the clone-specific signal-response curves. We modeled clones’ responses to Wnt as Gaussian functions, although the true response functions need not be Gaussian. Both misclassified pairs included a clone (clone 4) whose Chiron dose-response curve peaked near the lower boundary of the measured dose range, such that the left side of the response curve could not be directly measured. The fitted Gaussian therefore extrapolates the unobserved portion of this response curve, potentially affecting the predicted interaction between the clones.

Because the model’s three scaling parameters were fit across all eight clone pairs, we asked whether the model’s predictions generalized to pairs it had not seen. We therefore repeated the fitting procedure while withholding data, either a single clone-clone pairing or all pairings involving a given clone, refitting `c`, `K`, and `a` on the remaining pairs and then predicting the 120 hours proportions of the withheld pairs from each clone’s measured Wnt3a production and Chiron dose-response alone (**Extended Data Figure 16**). Predicted and measured proportions remained correlated for data the scaling had never seen (r = 0.53 withholding a pairing, r = 0.65 withholding a clone; **Extended Data Figure 16C**). The model also assigned the correct interaction class to 4 of 8 held-out pairings, compared with 1 of 8 for a null model in which each clone grows at its intrinsic rate (**Extended Data Figure 16A-B**). The interaction-free null classified every pairing as competitive and was correct only for the single competitive pair we observed. Prediction error on withheld proportions was lower for the reciprocal proportion control model when 2 through 6 of the 8 pairings were withheld (p < 0.001 for each), and the two models were indistinguishable only when 7 of 8 pairings were withheld, leaving a single pair from which to fit (**Extended Data Figure 16D**). Measured Wnt production and response therefore predict not just whether two clones interact, but which of the three behaviors they produce, from measurements made on each clone alone.

Together, our results suggest that measurements of Wnt signal-response functions and signal production levels of individual clones are sufficient to make both qualitative and quantitative predictions of clonal growth interactions.

## Discussion

In many developmental systems, clones have been thought to grow independently, with differences in clone size emerging from stochastic factors or intrinsic differences in growth rates among clones^7,8^. Underlying this view is the assumption that clones descended from the same parental line are unlikely to differ beyond their intrinsic growth rates. Under this assumption, clonal composition would change through differences in growth, rather than through interactions that depend on which clones are present and their relative abundance. However, given growing evidence of heritable differences among clones in development^2,3,45–47^, an important question is how these differences can shape the abundance of different clones over developmental time. In this work, we find that clones derived from a single parental line differ in their production of Wnt and in the Wnt level at which their growth is maximized, and these heritable differences are the basis of a mechanism by which clones can regulate each others’ growth within a developing tissue.

How might heritable differences among clones determine their growth interactions? Clone-clone competition has provided one prominent framework for describing clone growth interactions, with classic experiments in *Drosophila*^48^ revealing that differences in cellular fitness can shape the clone composition of a tissue by causing one population to expand at another’s expense. More recent literature in gastruloids^21^ has identified competitive behavior among cells at early stages of gastruloid development and, importantly, shown that this competition can be suppressed by activating Wnt signaling. Our findings identify a distinct mode of cooperative clonal interactions: compensatory growth, in which clones in unequal proportions can promote one another’s growth, allowing a less abundant clone to catch up with a more abundant one. We identify Wnt as a pathway capable of coordinating compensatory growth in gastruloids.

To explain these results, we devised a quantitative model of “reciprocal proportion control” in which compensatory growth arises from communication among clones. Heritable differences in clones’ Wnt signaling characteristics can drive their proportions toward a stable equilibrium. The model requires only three globally-fitted parameters, since signal production and responses are measured, and these three parameters serve simply to scale the measurements. In a model that assigns an interaction coefficient to each pair, the number of parameters grows with the number of pairs, and a pairing that has not been observed cannot be anticipated. Here the per-clone parameters are measured rather than fit, and the three fitted constants are global, shared across every clone and every pair. Because our model does not require fitting parameters specific to each clone pair, its predictive performance in leave-one-pair-out analyses demonstrates that measured clone-specific properties can be used to predict interactions between clones not used to fit the model.

Importantly, our model is, to our knowledge, the first to show that reciprocal proportion control in a mammalian system can emerge from variation in a single shared signaling pathway, without direct clone recognition or clone-specific signaling systems^34,49^. The model is a simple mechanism for coordinating growth among closely related cells because the absence of a distinct signaling system for each clone seems more plausible for closely related cells than each clone having evolved its own recognition machinery. Reciprocal proportion control has similarities with dynamical compensation^50^, whereby a secreted signal controls the size of the secreting population of cells (e.g. insulin levels regulating pancreatic beta cell mass^51^); however, our model, unlike dynamical compensation, describes the behavior of interacting cellular populations.

Our experiments consider pairs of clones, but the model does not necessarily carry any such restriction. In a population of many clones drawn from a distribution of production rates and optima, some subsets would compensate while others would be excluded. Compensation and competition are therefore not alternative mechanisms but different regions of the same parameter space, and which one a given pairing occupies is set by how the clones’ parameters relate to one another. Therefore, our model, which predicts the existence of compensatory growth, is also consistent with the loss of clonal lineages observed in many developing tissues, including gastruloids^21^.

Gastruloid development involves not only proliferation, but also differentiation; and while our measurements argue against fate differences as the sole or primary factor accounting for the observed compensatory growth, we do not yet resolve whether growth control and fate specification constrain one another or whether the two are set independently. Much of the evidence pertaining to the robustness of tissue composition and cell type proportions in development describes control over how pluripotent progenitor cells tune their fate outcomes to ensure consistent outcomes^52,53^, but is largely agnostic to clone dynamics. Simultaneously tracking clone identity, proliferation, and cell fate over developmental time will be important for determining whether reciprocal proportion control also contributes to the robustness of cell-type composition.

More broadly, compensatory growth may help maintain clonal diversity during development^54^. In light of emerging evidence that reducing clonal diversity can compromise gastruloid self-organization^2,3^, mechanisms that prevent individual clones from becoming overrepresented or being lost may help preserve the diversity needed for robust tissue organization^55,56^. Whether there is an optimal level of clonal diversity for self-organization, and whether compensatory growth helps maintain it, remain open questions.

## Data and code availability

All raw and processed data, as well as code for analyses performed in this manuscript, can be found via: https://github.com/vayyappan/RPC_Paper. Code pertaining to simulations and movies can also be accessed via: https://github.com/arjunrajlab/rpc-model.

## Acknowledgements

We thank all members of the Raj lab for scientific discussion and comments on the manuscript and data visualization. In particular, we thank Catherine Triandafillou and Grant Kinsler for helpful advice and discussions. We thank Catherine Triandafillou for establishing the fluorescence-based clone tracing scheme. We thank the Sydney Shaffer lab, particularly Sydney Shaffer and Connor Hennessey, for assistance and equipment with sequencing. We thank the Jared Toettcher lab for their discussion and expertise with the gastruloid workflow, as well as for their gift of the E14-tg2a cell line. We thank Alfonso Martinez Arias and Jordi Garcia-Ojalvo for their helpful feedback and insights. We thank the Children’s Hospital of Philadelphia Flow Cytometry Core for their assistance with Flow Cytometry.

A.R. acknowledges support from a center grant from the Mark Foundation for Cancer Research, NIH Director’s Transformative Research Award R01 GM137425, NIH R01 CA238237, NIH R01 CA232256, and NIH 4DN U01 DK127405 as well as the Samuel Waxman Cancer Research Foundation, and the Templeton Foundation (63532). V.A. acknowledges support from NIH T32 148377.

## Author contributions

V.A. and A.R. conceived and designed the project under the supervision of A.R. V.A. designed and performed experiments. V.A. and A.R. wrote the manuscript. All authors read and approved the final manuscript.

## Declaration of interests

A.R. receives royalties related to Stellaris RNA FISH probes. A.R. is the Chief Scientific Officer at Cellular Intelligence. A.R. serves on the scientific advisory board of Spatial Genomics. A.R. is the founder of CytoPixel Software. All other authors declare no competing interests.

## Declaration of generative AI and AI-assisted technologies

During the preparation of this work, the authors used ChatGPT and Claude to generate and improve code for analyses and to suggest improvements to the clarity and flow of the text. The authors reviewed and edited the content and take full responsibility for the content of the manuscript.

## Methods

### Mathematical Modeling of Reciprocal Proportion Control

We developed a simple model to test how clonal differences in signaling could generate stable clone compositions. Each clone is assumed to have a unimodal growth response to signal with a distinct “optimal signal level” (`θ`) producing maximal growth. We do not explicitly model cell death. Each clone’s growth rate (`λ`) is modeled as a Gaussian function of signal level (`S`):

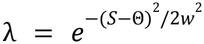

Here, `w` represents the width of the growth response. The amplitude was fixed at 1 for all clones so growth rates represent relative rather than absolute proliferation rates. For the model, it is assumed that the signal is well-mixed and shared among all clones. For a pair of clones (A and B), the signal level `S` is, as a function of the fraction f of the gastruloid occupied by clone A as follows:

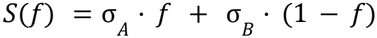

Here, σ refers to the signal production by a given clone. For simulations involving these equations, clone proportions were computed over a time horizon of 8 simulated rounds of cell division `T_H = 8ln(2)` using fourth-order Runge-Kutta integration with 300 time steps. During numerical integration, `f` was constrained to {10^−9^,1-10^−9^} when evaluating the derivative; output values were constrained to [0,1].

Interior steady-state compositions were solutions to λ_A_ = λ_B_. The stability of interior fixed points were evaluated by linearizing around the fixed point fraction `f*`. Defining μ = f*(1−f*)·(dg/df)|_{f=f*}_ interior states with `μ` <0 were classified as stable/attracting while those with `μ` > 0 were considered unstable/repelling.

### Spatial Agent-Based Model

An agent based model was also built. Cells of two “clones” were initialized independently on a square lattice at specified starting ratios. Simulations used a 40×40 lattice for parameter sweeps. Each cell sensed the local moor neighborhood with defined radius (δ) including the cell itself with boundary neighborhoods clipped to the lattice. At each update a cell divided with probability 0.05r_k_ where r_k_ corresponds to a clone-specific growth rate and replaced one of its eight neighboring sites, shifting cells along the lattice. The lattice was expanded to accommodate cell division. Simulations were run for 250 generations for parameter sweeps and 500 generations for representative simulations, and the equilibrium output was quantified as the ratio of clone populations, with starting proportions for a given clone in a pair initialized at 0.2, 0.5, and 0.8 with two stochastic replicates per condition.

### Classification of Modeled Interaction Classes

Each clone pair was assigned an interaction regime from the fixed-point structure of its governing equation. Writing g(f) = λ_A_(S(f))-λ_B_(S(f)) for the growth-rate difference at composition `f`, where `S(f)` is the signal produced by that mixture, `g` was evaluated on a uniform grid of 4001 points spanning the open interval (0,1). A sign-change at which `g` passes from positive to negative is a stable interior fixed point. Pairs possessing at least one such crossing were classified as “compensating;” pairs with no interior crossing, where one clone grows faster at every mixture were classified as “competitive;” and pairs lacking an interior crossing or whose only interior crossings are unstable, so that composition is driven away from the interior toward whichever boundary it starts nearer, were classified as “neutral.”

Because this classification is asymptotic while the experiment is of finite duration, it was accompanied throughout by an estimate of how far each pair can travel toward its attractor within the modeled experimental window `T_H = 8ln(2)`. As the seeding compositions lie far from `f*`, we compared the simulated spread of the three predicted endpoints from seeds of 0.2, 0.5 and 0.8 at `T_H`, relative to the seeding spread of 0.6. Clone pairs predicted to be compensating in principle but indistinguishable from neutral behavior over 120hr are thus reported as neutral.

### Cell Culture

Experiments were performed using cell lines generated from E14-tg2a mouse embryonic stem cells (ATCC CRL-1821). mES cells were thawed and plated on 25cm^2^ cell culture flasks coated with 0.1% gelatin. Cells were grown in 2i + LIF media comprising GMEM (Millipore Sigma, G6148) supplemented with 10% ESC qualified fetal bovine serum (R&D Systems, S10250), 1x GlutaMAX (Gibco, 35050–061), 1x MEM non-essential amino acids (Gibco, 11140– 470 050), 1 mM sodium pyruvate (Gibco, 11360–070), 100 μM 2-mercaptoethanol (Gibco, 471 21985–023), and 100 units/mL penicillin/streptomycin (Gibco, 15140–122), 1000 units/mL LIF (Millipore 473 Sigma, ESG1107), 2 μM PD0325901 (Tocris, 4192), and 3 μM CHIR99021 (Tocris, 4423). Cells were maintained between 20% and 80% confluency and were passaged by aspirating growth media, washing with phosphate buffered saline (PBS, Gibco, 14190144), and trypsinizing for 5 minutes at 37C (TrypLE Express, Gibco, 12605028). Trypsin was quenched with 2i+LIF media and cells were subsequently centrifuged at 500rpm for 5 minutes and pelleted. Supernatant was aspirated and cells were resuspended in fresh media prior to replating. Passage ratios varied from 1:5 to 1:10.

For experiments involving bottlenecked mES cell clones, cells from a polyclonal population were passaged into 96-well plates at a density of 1 cell per well. These were grown for ∼2 weeks and colonies were imaged using an Incucyte S3 Live Cell Imaging Analysis System (Sartorius) with a 4× objective. Viable colonies were serially expanded into 24-well, 6-well plates and then 25cm^2^ cell culture flasks. These were allowed to grow before being used for experiments or frozen down for subsequent analysis. With the exception of experiments testing late-passage clones, experiments were performed on clones passaged 1-2 times after freezing, and vials were frozen at each round of passaging. Cell cultures were mycoplasma negative.

### Gastruloid Protocol

Gastruloids were grown in N2B27 media (1:1 mixture of DMEM/F-12 (Gibco, 11320033) and neurobasal medium (Gibco, 21103049), supplemented with 100 μM 2-mercaptoethanol, 1:100 N-2 (Gibco, 17502048), 1:50 B-27 (Gibco, 17504044), and 100 units/mL penicillin/streptomycin (Gibco, 15140–122)). E14-tg2a cells were trypsinized and pelleted, then washed twice with PBS with each wash followed by a 5-minute centrifugation at 500rpm. Cells were resuspended in N2B27 media and counted. To form gastruloids, 300 single cells in 40µl N2B27 media were pipetted into each well of an ultra-low attachment 96-well round-bottom microplate (Corning, 7007). These plates were then transferred to a cell culture incubator for 48h, after which each aggregate was administered 140µL of N2B27 media supplemented with 3µM Chiron. Media was replaced with 140µl fresh N2B27 without Chiron 24 hours afterward (at 72 hours after aggregation), and subsequently every 24 hours for the remaining 48 hours of the gastruloid protocol. Gastruloids were assayed either by imaging using an Incucyte, or by immunofluorescence, in which case samples were fixed for 2 hours in 4% PFA at 4 °C before being washed twice with PBS, or by seqFISH in which samples were fixed in 4% PFA before being permeabilized in 70% ethanol before embedding.

### Lineage Labeling

To generate the nuclear-localized fluorescent reporter constructs, eGFP, mOrange2, and mKate2 fluorescent proteins were cloned into a lentiviral backbone under the control of the EF1α promoter, as has been described^57^. Sequences encoding fluorophores were flanked by the SV40 nuclear localization signal. The constructs included the woodchuck hepatitis virus posttranscriptional regulatory element (WPRE). A β-lactamase (AmpR) resistance gene was used for bacterial selection.

Plasmids were amplified using plasmid electroporation into Endura electrocompetent Escherichia coli cells (Lucigen) using a Gene Pulser Xcell (Bio-Rad). An AmpR resistant clone was isolated and grown at 32 °C for 12-14 hours with agitation. Plasmids were isolated from the pelleted cells using the EndoFree Plasmid Maxi Kit (Qiagen, 12362) per the manufacturer’s protocol.

Lentivirus was produced by transfecting Lenti-X 293T cells with helper plasmids VSVG and psPAX2 using polyethylenimine (Polysciences 23966) in Opti-MEM (Thermo Fisher, #31985062). A mass ratio of 4:2:3 for plasmid DNA:VSVG:psPAX2 was used. The transfection mix was mixed and incubated for 15 minutes at room temperature before being added dropwise to the cell monolayer. Lentivirus was collected 24, 48, and 72 hours after transfection, pooled, filtered, and concentrated using ultracentrifugation. Lentiviral stocks were stored at −80 °C.

### Morphology Analysis

Experiments were conducted on a Nikon Ti-E with a 10X Plan-Apo objective with filter sets for Cy3, Atto647N, Alexa594, and Alexa488. Images were acquired with a 0.45 numerical aperture objective. Seven z-slices were obtained per image, and images were maximum-intensity projected to generate images for visualization. Images were analyzed with NimbusImage (https://www.nimbusimage.com/).

In particular, clone areas within gastruloids were manually segmented using NimbusImage. All segmented ROI’s carried a tag naming a clone, and the entire gastruloids’ areas were segmented as well. Each clone ROI was assigned to the whole-gastruloid ROI containing it, and areas of regions occupied by each clone were summed, and the fraction of the gastruloid cross-sectional area occupied by clone was calculated. For experiments involving clone-clone pairs and clone-bulk pairs, a single Z-plane was selected where the gastruloid outline was in-focus. For experiments performed involving a low-percentage of fluorescently labeled cells from a polyclonal population were added to an unlabeled bulk population, clone regions were annotated from each Z-plane and summed across Z.

For gastruloids under control conditions made from clone-clone pairs and clone-bulk pairs, we classify interactions among populations as “compensatory,” demonstrating convergence of clone proportions; “competitive,” where one clone takes over; or “neutral”, where clone proportions are stable over time. For each experiment (i.e., within each batch), clone interactions were classified as “compensatory” if lines fit to the 0-120hr trajectories of clone proportions were extrapolated to intersect between 5% and 95%, “competitive” if the intersection point was >=95% or <=5% and “neutral” otherwise. One notable edge case for which this classification does not work well is the pairing of clones 1 and 5, which does have an intersection point (i.e. the proportion trajectories are not parallel, and show very slow convergence). Therefore, classification was validated using two additional tests. First, within each replicate, we regressed the final fraction of gastruloid area occupied by a clone (per gastruloid) on the initially-seeded proportion. We computed the slope of initial versus final proportions, and considered an index `C = 1-|slope|` to represent an axis from neutral/no interaction (C∼0) to competitive or cooperative (existence of an interaction, C∼1). By this measure, the pairing of clone 1 and clone 5 would have C = 0.26, compared to C=0.92 for the compensating pair of clone 1 and clone 3. Additionally, we evaluate convergence by comparing the covariance of the initial and final clone proportions. By this latter test, the pairing of clone 1 and clone 5 could be classified as “neutral” since the 120hr covariance was 0.405, second lowest among pairs tested (neutral would be 0.6).

For our experiments involving labeled polyclonal populations, we trace the clones’ absolute area and the percentage of whole gastruloid occupied by each clone over time. We calculate the initial versus final clone sizes as the percent of gastruloid area occupied by each clone. Clone sizes are mean-normalized within each timepoint to account for differences in clone growth resulting from reasons independent of clone-clone growth interactions. We then plot the initial clone size against the change in clone size over time. Under a neutral null model, the relationship would be predicted to be flat, with a slope of 0.

As an additional quantification, we also calculated the growth of the absolute area of each of the clones over time and plotted this against the initial clone size. Neutral interactions would be reflected as a flat or positive relationship between initial clone size and clone growth. Because clones within a gastruloid are expressed as fractions of whole-gastruloid area, their residuals are not independent and the analytic standard error of the slope is correspondingly anticonservative. Confidence intervals and p-values were therefore obtained by a cluster bootstrap in which the gastruloid, rather than the clone, is the resampling unit. For each of B = 20,000 iterations, n gastruloids were drawn with replacement from the n gastruloids of that replicate and condition. All clones belonging to a drawn gastruloid were retained together so that within-gastruloid dependence was preserved, and the slope was refitted on the resampled set; iterations yielding fewer than two distinct predictor values were discarded. Reported intervals are the 2.5th and 97.5th percentiles of the resulting slope distribution. Two-sided p-values against a null slope of zero were obtained by inversion of that distribution as `p=2×min[(1+#{b*≤0})/(B+1),(1+#{b*≥0}/(B+1)]`, where the added unit counts the observed statistic among the resamples and prevents a p-value of exactly zero.

To test whether the size–growth relationship differed under IWP-2, we fit a location-scale mixed model: clone growth as a function of initial size, condition and their interaction, with experiment-specific intercepts and a random intercept per gastruloid. The residual variance was estimated separately for each condition. The joint null (equal slope and equal residual variance) was tested by likelihood ratio, calibrated by permuting condition labels between gastruloids within each experiment. Evidence for the absence of an association was quantified with a Bayes factor for the Pearson correlation between clone growth and initial size (uniform prior on ρ); a Bayes factor of 1–3 is conventionally weak and 3–10 moderate evidence for the null.

### Gastruloid Live Imaging

Gastruloids were immobilized in Matrigel for live imaging. Matrigel matrix (Corning #356231) was thawed overnight at 4 °C. Glass bottom 8-chambered imaging slides were chilled to 4C, and each chamber was coated with Matrigel reagent and then transferred to ice. Gastruloids were collected using 200µl pipette tips with the ends cut off and dispersed into the cooled Matrigel within each chamber. Slides were then warmed at 37 °C for 10 minutes to solidify the Matrigel, and 100µl N2B27 medium was added to each chamber. Samples were imaged using a Nikon Ti-E with a 4X or 10X Plan-Apo objective and kept in a microscope-mounted environmental chamber with controlled temperature, CO_2_, and humidity. Images were acquired every 60-90 minutes over 24-48 hours. Images were maximum-intensity projected to generate final movies.

### Gastruloid Immunofluorescence

Gastruloids were fixed in 4% PFA for 2 hours at 4C as described above and transferred to PBS with 0.2% Triton-X (PBST) for overnight incubation at 4C. We next added primary antibody (Human/Mouse Goat anti-Brachyury, R&D #AF2085) at a 1:400 dilution and incubated overnight at 4C. We next washed out the primary antibody, first with three back-to-back washes with PBSFT, followed by three washes of PBST spaced 1 hour apart, to allow the primary antibody to diffuse out of the gastruloid. We next administered secondary antibody (A647 donkey anti-sheep, Invitrogen #A21448) at a 1:400 dilution and incubated overnight at 4C. Next, we again washed out the secondary antibody with three back-to-back PBST washes, followed by three washes of PBST spaced 1 hour apart before imaging. Samples were then transferred to a glass-bottom 8-chambered imaging slide for imaging (Cellvis C8-1-N). Samples were imaged on a Nikon Ti-E with a 10X Plan-Apo objective with filter sets for Cy3, Atto647N, Alexa594, and Alexa488. Images were acquired with a 0.45 numerical aperture objective. Seven z-slices were obtained per image, and images were maximum-intensity projected to generate images for visualization.

### Flow Cytometry

Gastruloids were collected and pooled before being centrifuged at 1000*g. Media was aspirated, and gastruloids were resuspended in 1x DPBS before being manually dissociated. Samples were transferred to FACS tubes in 1x DPBS and kept on ice, and flow cytometry was performed using a Cytoflex-S flow cytometer (Beckman Coulter). Cells positive for GFP, mOrange2, or mKate2 were counted. In each experiment, gastruloids made from each pure clone were used as a positive control. Cell viability was assessed using GhostRed Live/Dead stain (1:1000). Samples were gated using forward and side scatter (FSC-A, FSC-H, SSC-A) and analysis was performed using <u>FloReada.io</u>. Observed marker frequencies were converted to clone fractions using two control samples acquired in the same session: an unlabelled bulk sample (dim GFP) gave the false-positive rate `β` in each marker gate, and a pure clone sample gave the detection ceiling `α`, defined as that sample’s marker percentage minus `β`. Clone fractions were then computed as `φ = (m_obs − β)/α`, where `m_obs` is the observed marker percentage of singlets. Because calibrated fractions are obtained by dividing by the pure-clone detection ceiling, any underestimate of that ceiling inflates both the level and the between-seeding-ratio spread of the reported fractions, biasing the analysis against detecting convergence; the convergence estimates reported here are therefore conservative.

### RNA sequencing and analysis

For bulk RNA-sequencing of 48h gastruloids, gastruloids were grown in 96-well plates, with 288 gastruloids each per clone. Gastruloids for each clone were pooled and centrifuged for 5min at 300xg, resuspended in PBS. After cell counts were taken, 100,000 cells per sample were centrifuged again at 300xg for 5min and resuspended in Zymo DNA/RNA shield (R1100-50). Samples were subsequently sent to Plasmidsaurus for 3’-end RNA sequencing and processed using their pipeline. Briefly, FASTQ files were assessed for quality using FastQC v0.1.12.1. Quality filtering was performed using fastp v0.24.0 with poly-X tail trimming, 3’ quality-based tail trimming, a minimum Phred quality score of 15, and a minimum length requirement of 50 bp.

Quality-filtered reads were aligned to the mm10 mouse genome using STAR aligner v2.7.11 with non-canonical splice junction removal and output of unmapped reads, followed by coordinate sorting using samtools v1.22.1. UMIcollapsev1.1.0 was used to remove PCR and optical duplicates, and RSeQC v5.0.4 and Qualimap v2.3 were used to assess alignment quality metrics, strand specificity, and read distribution across genomic features. Gene-level expression quantification was performed using featureCounts (subread package v2.1.1), with strand-specific counting, multi-mapping read fractional assignment, exons and three prime UTR as feature identifiers. Sample-sample correlations for PCA were calculated on normalized counts (TMM, trimmed mean of M-values) using Pearson correlation. Differential expression was performed using edgeR v4.0.16 using filtering for low-expressed genes with edgeR::filterByExprwith default values.

To ask whether any transcript could stand in for measured Wnt3a/cell as the model’s signal-production term, we scored every gene by how well the model predicted the clone-pair endpoints when that gene’s expression was used in place of the ELISA measurement. 3′ RNA-seq counts from two sequencing runs (run 1: clones 1, 3 and 5; run 2: clones 2, 3, 4 and 5) were converted to counts per million (CPM) per library. These were averaged over replicate libraries within each clone, and then over the two runs for the clones sequenced in both (clones 3 and 5). Genes detected in both runs were retained without a CPM threshold. A composite “total Wnt” (summed CPM of Wnt3, Wnt3a, Wnt8a and Wnt8b) was added, and genes with no variation across clones were discarded, leaving 32,441 genes. For each gene, log(CPM + 0.05) was centered across the five clones and rescaled to the standard deviation of the clones’ fitted Chiron optima, then offset by the mean optimum. The resulting profile was used directly as the clones’ signal production σ. All other parameters were held at their globally fitted values (per-clone optima, response widths `α·w`, and `c` and `κ`), so no ELISA measurement enters the score. For each of the eight measured clone pairs, the model (df/dt = f(1 − f)(λ_A_ − λ_B_), integrated over eight doublings) predicted the 120hr fraction of the first-named clone from seeding fractions of 20, 50 and 80%. For computational efficiency, predictions were interpolated bilinearly from a 70 × 70 grid of (σ_A_, σ_B_). Each pair’s root-mean-square error was computed against the measured 120hr fractions. Each gene is summarized by its mean RMSE across the eight pairs and by the fraction of pairs predicted with RMSE < 0.25; values in parentheses are the gene’s percentile among all scored genes. Genes were grouped in advance into Wnt-pathway genes (*Wnt3*, *Wnt3a*, *Wnt8a*, *Wnt8b*, total Wnt, *Porcn*, *Tcf7*, *Fzd2*, *Axin2*, *Sfrp2*), ligands of other signaling pathways (*Nodal*, *Lefty1/2*, *Gdf1/3*, *Bmp2/4*, *Chrd*, *Fgf4/5/8*, *Jag1/2*, *Dll1/3*, *Dlk1*, *Shh*) and 23 housekeeping genes^58,59^ (*Actb*, *Gapdh*, *Tbp, Hprt1*, *B2m*, *Pgk1*, *Ppia*, *Rpl13a*, *Rplp0*, *Sdha*, *Ubc*, *Ywhaz*, *Tubb5*, *Polr2a*, *Eef1a1*, *Eef2*, *Rpl4*, *Rps18*, *Actg1*, *Aldoa*, *Eno1*, *Ldha*, *Tpi1*). Wnt-pathway genes were compared with all other genes by a two-sided Wilcoxon rank-sum test.

### ELISA

We measured concentrations of Wnt3a in gastruloids as follows. We used Novus Biologicals mouse Wnt3a ELISA kit (Novus #NBP3-55675), following the manufacturer’s protocol. We measured the absorbance at 450nm, verifying the absorbance signals using a standard curve.

Because we were interested in Wnt contained within each aggregate, gastruloids made from each clone were pooled and centrifuged at 1000xg. Media was then aspirated, and samples were washed using 1xDPBS to remove residual media before cell lysates were prepared per kit instructions.

### Chemical Perturbations

To identify signaling pathways involved in clone proportion control in gastruloids, varying doses of activators and inhibitors of Wnt, Fgf, Nodal, Notch, and BMP signaling were administered. For comparison of the effect of chemical perturbations versus control conditions, the fraction of each clone was measured in each gastruloid at 120hr across three initial seeding fractions (0.2, 0.5, 0.8). Two tests were performed to determine whether a perturbation respectively established or abolished compensatory growth. First, convergence was summarized by a score s `= min(E[f| 0.2] − 0.2, 0.8 − E[f | 0.8])`, where `E[f | x]` is the mean 120hr fraction of gastruloids seeded at proportion `x`. This score is positive only when the low-seeded and high-seeded populations both move toward an interior composition; taking the minimum of the two arms prevents a large displacement on one side from compensating for movement in the wrong direction on the other, so that `s` tests the two-sided restoring property that defines compensation rather than net displacement. The effect of each perturbation was taken as `Δs = s(perturbation) − s(control)`, computed within a batch so that batch-level differences in composition cancel, and averaged across batches. Significance was assessed by a permutation test. The condition label was shuffled within each replicate × seeding-ratio cell,and `Δs` recomputed, B = 20,000 times. Tests were one-sided, for perturbations applied to clone pairs demonstrating or lacking compensatory growth. Therefore, p-values are computed as (`1 + #{Δs* ≤ Δs})/(B + 1)`, giving a resolution limit of 5 × 10⁻⁵; values at that limit are reported as < 5 × 10⁻⁵.

As another test, the dependence of endpoint on seed was evaluated directly by computing the strength of “frequency-dependent growth”^60^ in clone pairs. Per gastruloid the 120hr fraction and its nominal seeding fraction were clipped to [0.01, 0.99] and logit-transformed, and the displacement `gr = logit(f`₁₂₀`) − logit(seed)` was regressed on `logit(seed)` with condition as an interacting factor. The seeding × condition interaction tests whether the perturbation alters the slope of the seeding-to-endpoint relationship. Tests are two-sided. This statistic responds to any change in slope, including one produced by a single seeding arm.

### Model Fitting

Parameters used to predict the behavior of clone pairs evaluated in this manuscript were extracted as follows. First, an ELISA was used to measure Wnt3a signal production by each clone as described above and would be used to compute a signal production for each clone σ. The fold-change in Wnt3a/cell versus bulk was used as follows for each clone `i`: log z_i_ = log(FC_i_)-mean(log(FC))

To determine the growth behavior of each clone in response to signal, gastruloids were generated from each clone. From 48-72h of the gastruloid’s development, Chiron was administered with the dose varied. Gastruloid size was measured at 120h as described above to generate a dose-response relationship between gastruloid size and Chiron dose. A Gaussian curve was fitted (nonlinear least squares, NLS) as area = base + amplitude * e^−((ln(dose + D)-θ)^2/2w^2)^ where base refers to the baseline size of gastruloids and amplitude refers to the height of the size response above baseline. D was chosen as 0.5. The value `θ` was extracted from this fit as the Chiron dose at which gastruloid size was maximized. To then calculate the width of the signal response curve, the max-slope width was used, because the measured curves constrained the steep portion of the non-monotonic area versus dose relationship more than the tails. To do so, dose was converted to log-dose units L_i_ = ln(d_i_+0.5) for each dose d_i_. At each dose, slope s_i_ was computed as s_i_ = (A_i+1_-A_i_)/(L_i+1_-L_i_)) for gastruloid area `A`. The maximum absolute slope s_max_ = max|s_i_| was then obtained, and the max-slope width was calculated as 0.6065[(max(A)-min(A))/s_max_].

With measured parameters in hand, global scaling was applied. Signal production values were transformed as `c + K(measured Wnt3a production)` and response width was transformed as a(w_measured_) Scaling parameters were obtained by fitting to experimental data on 8 clone-clone pairs. Scale parameter values were optimized by minimizing the unweighted root-mean-square error (RMSE) across all 3 ratios x 8 clone pairs = 24 endpoints. Optimization was performed using the default Nelder–Mead implementation of `optim()` in R, with a maximum of 600 iterations and a relative tolerance of (10^{-8}). To reduce dependence on the initial parameter values, optimization was performed from five starting parameter sets. The solution with the lowest RMSE across the five optimization runs was retained. Candidate parameter sets yielding non-positive values of optimal signal for growth `θ` or response width `w` were assigned an objective value of 9 and were therefore excluded from the feasible parameter region during optimization. The chosen scaling parameter values were `c = 2.8, K = 4.706, a = 2.353`.

