## Extended Data for "Wnt Drives Clone Cooperation through Reciprocal Proportion Control"

Extended Data Figures 1-16, Supplementary Movies 1-7

### Extended Data Figure 1

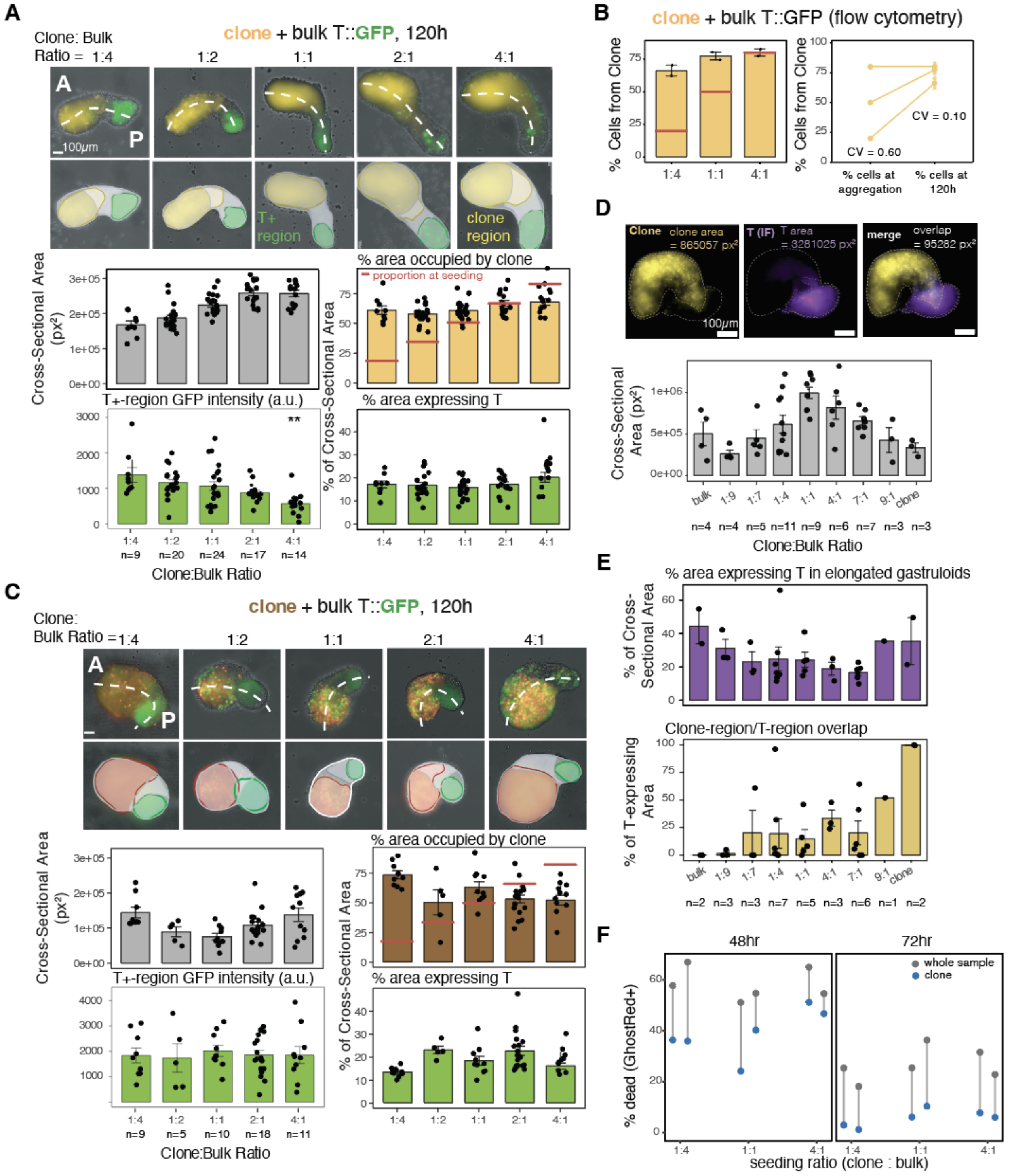

**Extended Data Figure 1. Evidence of compensatory growth in chimeric gastruloids made from two clone-bulk combinations. (A)** Representative images and quantification of whole gastruloid size, as well as the proportion of whole gastruloid cross-sectional area occupied by a mES cell clone in chimeric gastruloids comprising a fluorescently-labeled clone and bulk mES cells in ratios of 1:4, 1:2, 1:1, 2:1, and 4:1. Also shown are plots comparing the fluorescent intensity and size of the T-expressing domain in these gastruloids. **(B)** Flow cytometry analysis of chimeric gastruloids containing the bulk mES cells and the same clonal line as in **(A).** The % of cells from the clone is shown as a bargraph, comparing gastruloids comprising cells from the clone and bulk in ratios of 1:4, 1:1, and 4:1. Red horizontal lines show the expected percentages if the initial ratios of clone to bulk were preserved over the course of gastruloid development; n=2 replicates comprising 16 pooled gastruloids each. A second visualization is shown comparing the initial proportion of the clone at the time of seeding and the final measured clone proportions at 120hr. **(C)** Representative images and quantification of whole gastruloid size, as well as the proportion of whole gastruloid cross-sectional area occupied by a second mES cell clone in chimeric gastruloids comprising a fluorescently-labeled clone and bulk mES cells in ratios of 1:4, 1:2, 1:1, 2:1, and 4:1. Also shown are plots comparing the fluorescent intensity and size of the T-expressing domain in these gastruloids. **(D)** Representative image of a chimeric gastruloid comprising unlabeled bulk mES cells and fluorescently labeled cells from a single clone. The gastruloid was immunostained for T, and annotations are shown for the region of the gastruloid occupied by cells from the clone and for the region of the gastruloid positive for T. A bargraph shows gastruloid size across different clone:bulk ratios. The largest gastruloids appear at a clone:bulk ratio of 1:1. The number of gastruloids per condition is listed below the x-axis. **(E)** Bargraphs showing the % of gastruloid area expressing T across different clone:bulk ratios and the fraction of the T-expressing region occupied by cells from the labeled clone. **(F)** Flow cytometry of chimeric gastruloids, comparing the % of dead (GhostRed+) cells from a labeled clone across different clone:bulk ratios.

### Extended Data Figure 2

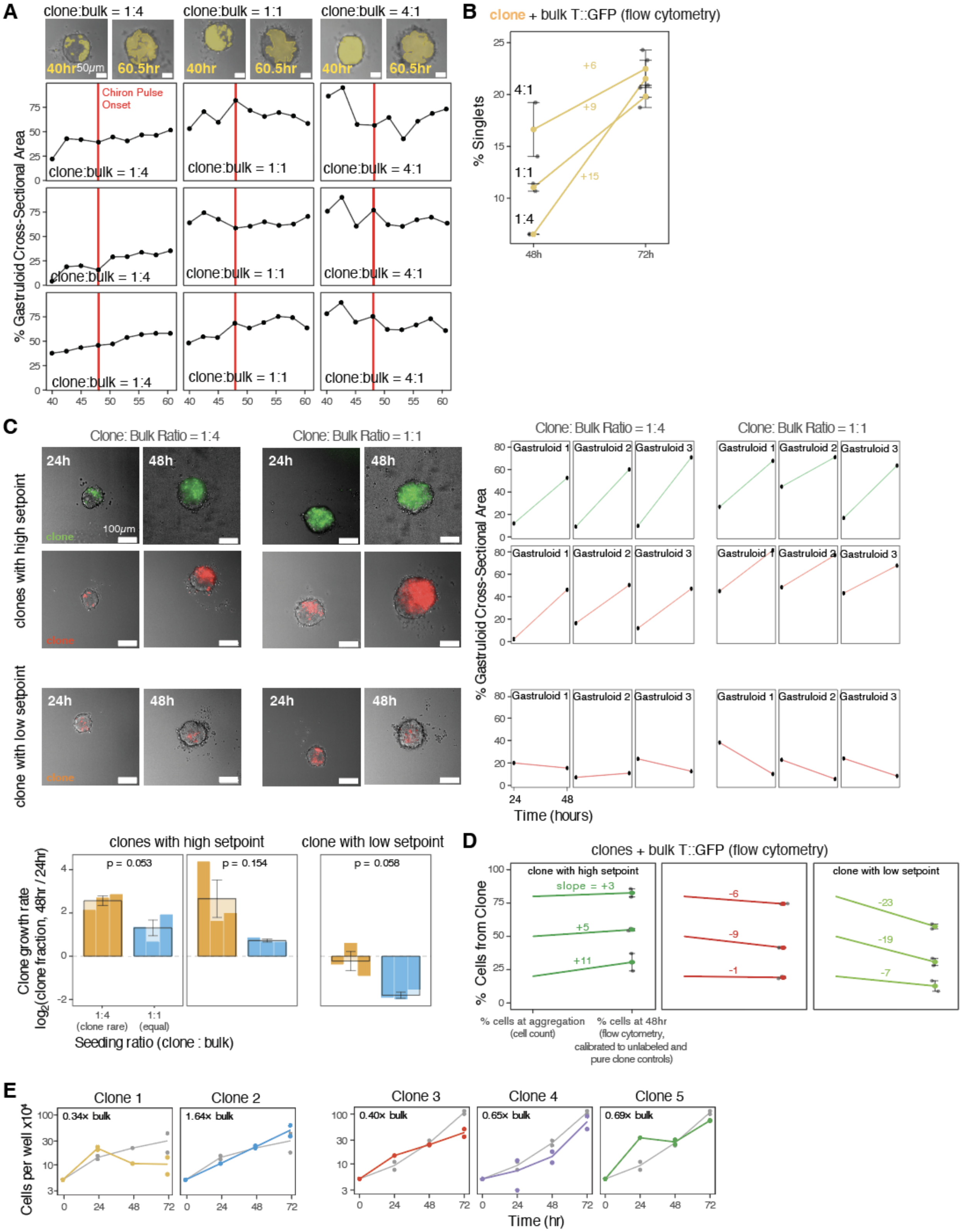

**Extended Data Figure 2. Evidence of compensatory growth early in gastruloid development. (A)** Representative images from gastruloid live-imaging from 40-60 hours after aggregation. Images show gastruloids comprising cells from a labeled clone and unlabeled bulk mES cells aggregated at ratios of 1:4, 1:1, or 4:1. Line plots show the % of gastruloid cross-sectional area occupied by the clone over time for three gastruloids. An exact permutation test was performed to test for convergence of clone proportions across initial ratios, with a two-sided p-value of 0.024. **(B)** Flow cytometry of gastruloids comprising cells from a labeled clone and unlabeled bulk mES cells aggregated at ratios of 1:4, 1:1, or 4:1 at 48hr and 72hr after aggregation; n=2 replicates comprising 16 pooled gastruloids each. **(C)** Comparison of clone proportions in clone-bulk chimeric gastruloids at 24hr and 48hr after aggregation, for 3 clones aggregated with bulk mES cells at ratios of 1:4 and 1:1. Shown are representative images (*top left*), line graphs showing proportions at 24hr and 48hr (*top right*), and bargraphs comparing the change in clone proportion over time between clone-bulk ratios. **(D)** Line plots describing flow cytometry of chimeric gastruloids including the three clones described in **(C),** aggregated with bulk mES cells at ratios of 1:4, 1:1, and 4:1. The change in clone proportion between the time of seeding and the time of flow cytometry is written above each line. **(E)** Cell counts for 5 clonal mES cell lines grown in 2D (monolayer) culture, each shown against the bulk line grown alongside it (grey). Cells were seeded at 50,000 per well at 0 h. Wells were counted at 24, 48 and 72 h. Points are individual wells (1–2 per time point) and lines connect the means. The y-axis is log scale. Clones were measured in two experiments (clones 1 and 2; clones 3, 4 and 5), with bulk included in both. Each clone is compared only with bulk from its own experiment. The number in each panel is the clone's mean count at 72 hours divided by the same-experiment bulk mean at 72 hours.

### Extended Data Figure 3

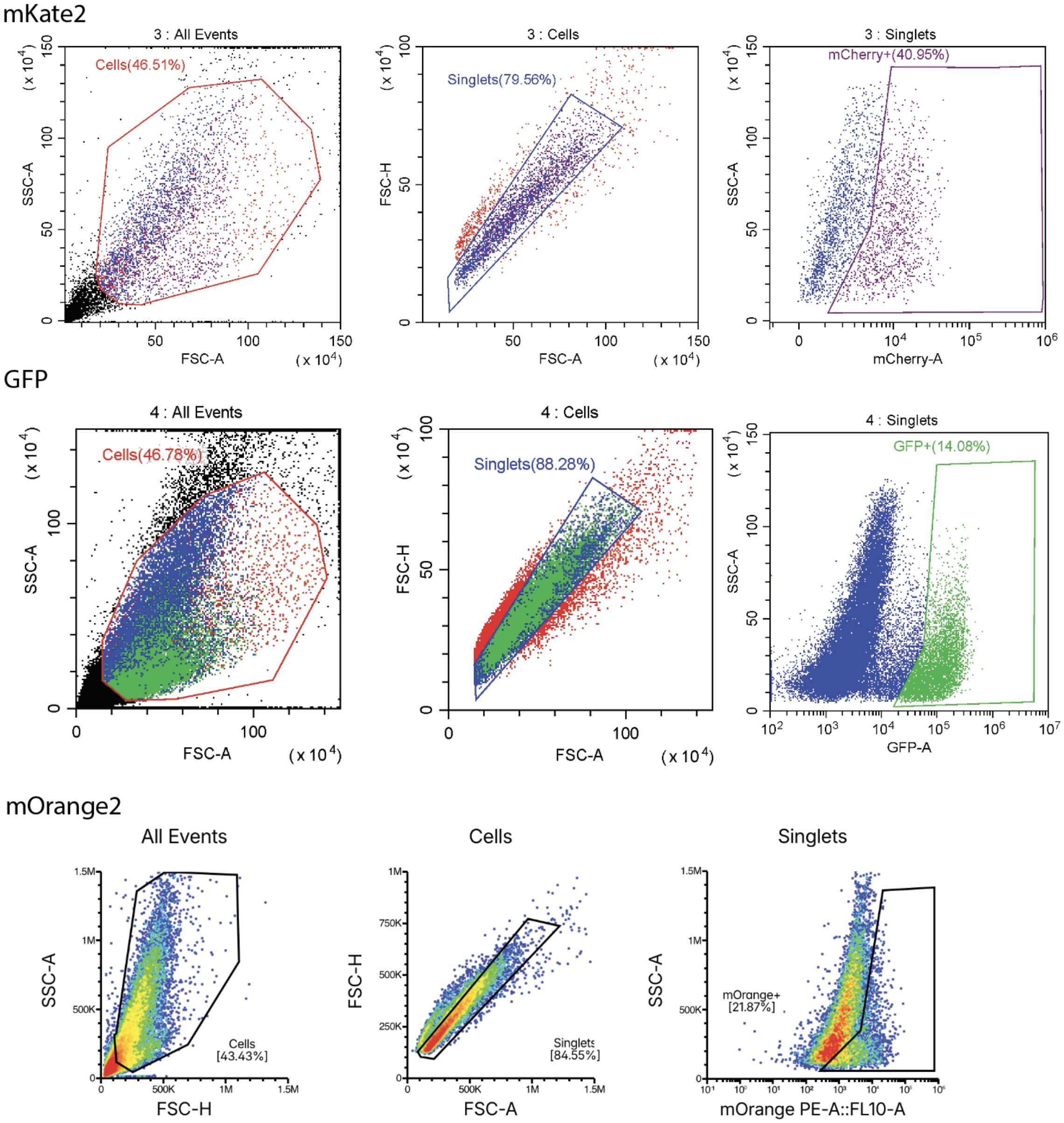



**Extended Data Figure 3. Flow cytometry gating strategy.**

### Extended Data Figure 4

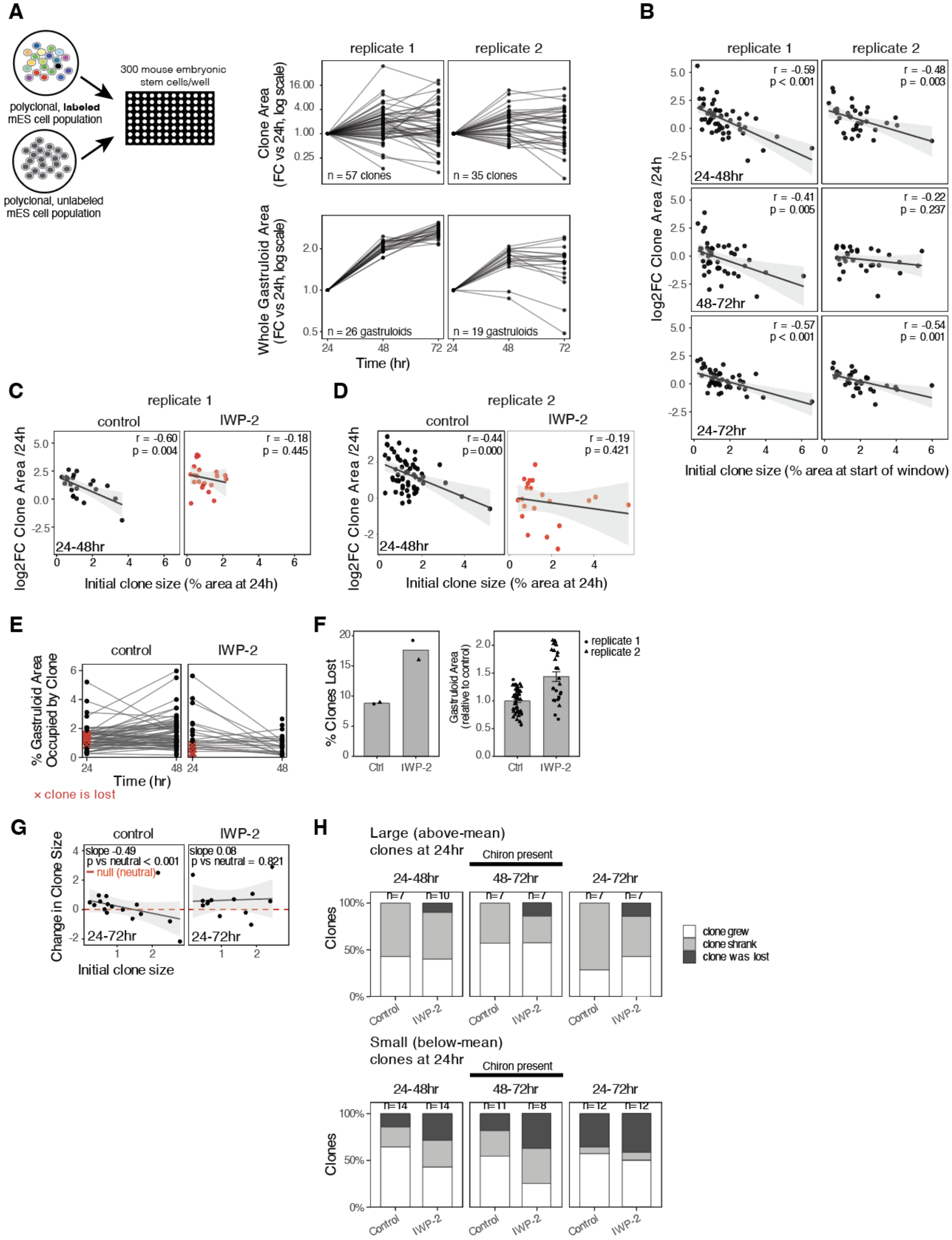

**Extended Data Figure 4. Additional evidence for negative frequency-dependent growth among mES cell clones.** **(A)** Time course of clone size and whole gastruloid size over the first 72 hours of gastruloid development following aggregation. **(B)** Scatterplots showing initial clone size at 24hr or 48hr after aggregation versus clone growth rates. Bootstrapped p-values are shown, testing against the null hypothesis that clone size and growth rate are uncorrelated. **(C)** Scatterplots showing initial clone size at 24hr or 48hr after aggregation versus clone growth rates, comparing control conditions against Wnt inhibition (IWP-2). Bootstrapped p-values are shown, testing against the null hypothesis that clone size and growth rate are uncorrelated. **(D)** Scatterplots showing initial clone size at 24hr or 48hr after aggregation versus clone growth rates, comparing control conditions against Wnt inhibition (IWP-2) in a second replicate experiment. **(E)** Line plots showing changes in % area occupied by mES cell clones between 24 and 48hr after aggregation. Clones lost either due to cell death or being undetectable in imaging data are denoted with red x’s. **(F)** Comparison of the % of clones that are lost between control and IWP-2 conditions by 48 hours. Gastruloid size at 48 hours is shown in the adjacent facet as a reference. Individual data points correspond to individual gastruloids, and the shape of each point corresponds to experimental replicate. **(G)** Scatterplot comparing initial (24hr) clone size vs. change in clone size over 24-72hr in polyclonal gastruloids under control and Wnt-inhibited (4µM IWP-2) conditions to test whether differences persist after addition of Chiron. A solid black line represents a linear fit to the experimental data. A red dashed line is drawn to correspond to the neutral null predicted relationship between initial size and 24-hour difference in size. **(H)** Stacked bargraphs showing a comparison of clone fate (grows, shrinks, is lost) between control and IWP-2 conditions over 24-48, 48-72, and 24-72hr. The number of clones (n) is listed above each bar.

### Extended Data Figure 5

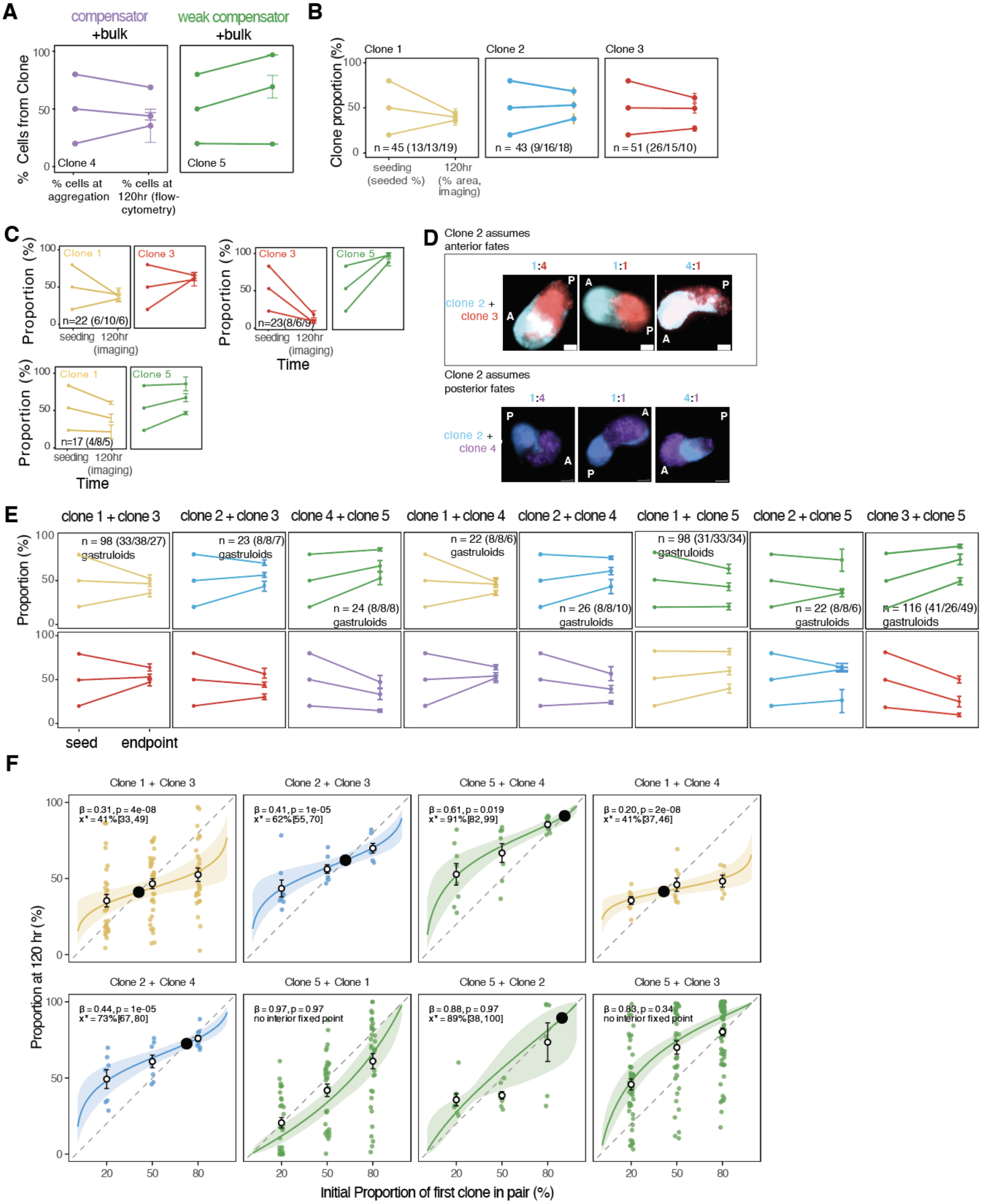

**Extended Data Figure 5. Demonstration of different classes of clone growth interactions in clone-bulk and clone-clone chimeric gastruloids. (A)** Line plots describing flow-cytometry of chimeric (clone-bulk) gastruloids at 48hr after aggregation. Two clones are shown, one “compensator” and one “weak compensator”, and linegraphs show the change in proportion of cells belonging to the labeled clone over the 120hr hours after aggregation. The “strong compensator” is identified by a narrower range of final proportions (at 120hr), while the weak compensator does not show a narrowing of proportions across initial aggregate compensations. **(B)** Line plots showing the proportion of gastruloid cross sectional area at 120hr occupied by each of three labeled clones in chimeric (clone-bulk) gastruloids as identified by imaging. **(C)** Additional replicate data for the growth behaviors among clone pairs (clone 1+clone 3, clone 1+clone 5, clone 3+clone 5). **(D)** Example of a clone pair that shows compensation when it adopts anterior fates and when it adopts posterior fates. **(E)** Line plots showing the proportion of gastruloid cross sectional area at 120hr occupied by each clone in chimeric (clone-clone) gastruloids for 8 clone pairs. 5 of the clone pairs are classified as having compensatory growth. Here, clone 1+clone 3, clone 1+clone 5, and clone 3+clone 5 include data from 3 biological replicates (one representative example of each is shown in **Figure 1** and a separate replicate is shown in **(C). (F)** Maps showing predicted fixed points in clone proportion. Each panel plots each gastruloid's share of the first-named clone at 120 h against its seeded share. The dashed grey line corresponds to the neutral null, where initial and final proportions are equal. Each colored curve represents fit of $\text{logit}(\text{share at 120 h}) = \alpha + \beta \cdot \text{logit}(\text{seeded share})$. Shares are clipped to 1–99%. Shaded bands represent a 95% bootstrap interval (2,000 resamples of gastruloids within each seeding). Open circles show mean ± SEM, and the filled black circle represents the predicted fixed point $x^* = \text{logistic}(\alpha / (1 - \beta))$. $\beta = 1$ is the neutral expectation, i.e., seeded proportions are kept, up to a constant growth advantage of one clone. $\beta < 1$ means the seedings converge toward $x^*$. A significant $\beta < 1$ with $x^*$ near 0% or 100% means one clone takes over. Holm-corrected p-values are listed, which compare experimental values from the neutral null.

### Extended Data Figure 6

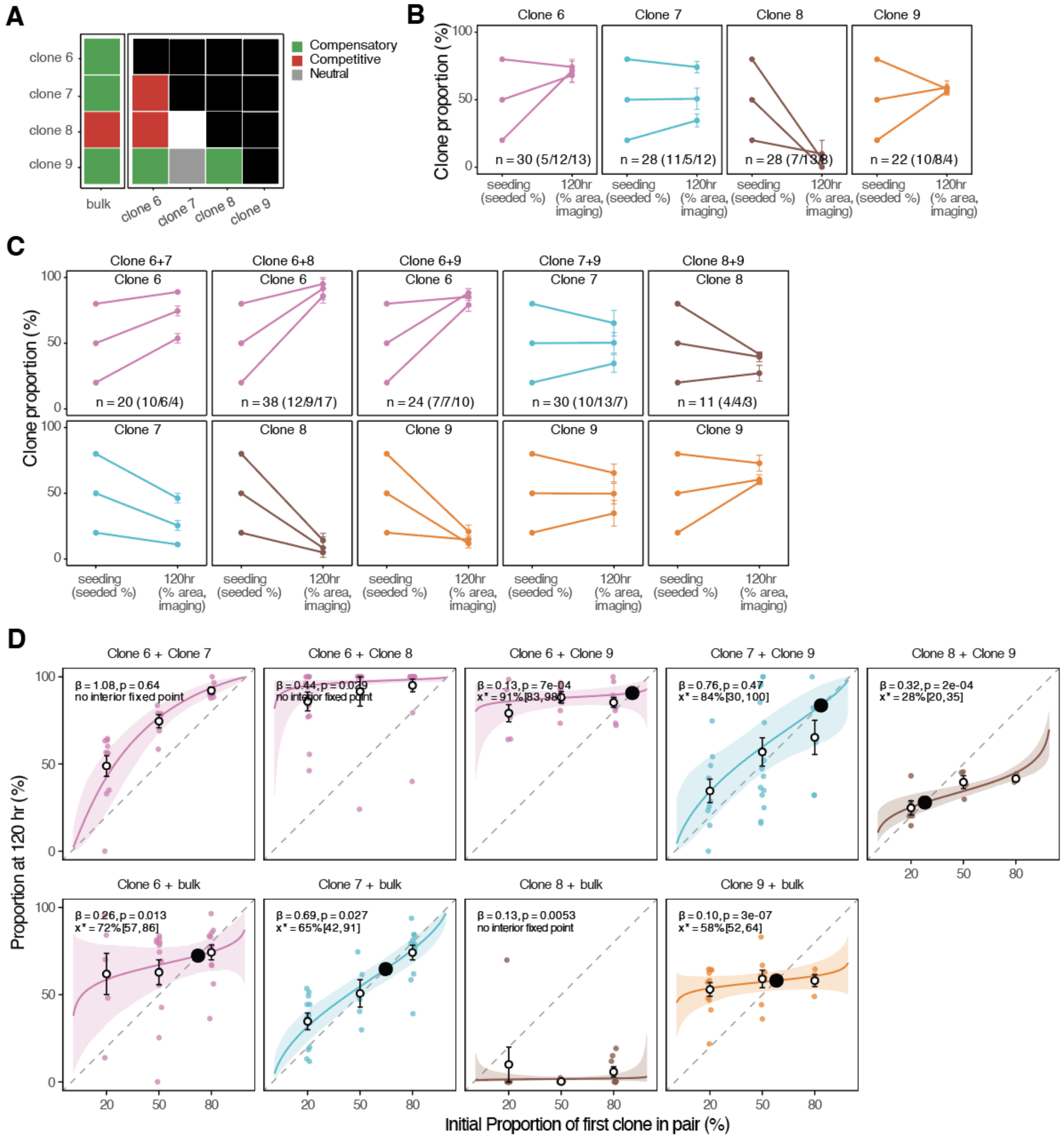



**Extended Data Figure 6. Further evidence for different classes of clone growth interactions in additional clone-bulk and clone-clone chimeric gastruloids. (A)** Classification of clone growth interactions in clone-bulk and clone-clone chimeric gastruloids, as in **Figure 1G**, and as described in detail in **(D)**. Since some clones are labeled with the same fluorophore, segmenting cells from either clone in a pair may not be possible. Therefore, white boxes in the grid correspond to clone pairs for which growth interactions could not be measured. **(B)** Line plots showing change in clone fraction from seeding to 120hr in clone-bulk chimeric gastruloids. **(C)** Line plots showing change in clone fraction from seeding to 120hr in clone-clone chimeric gastruloids. **(D)** Maps showing predicted fixed points in clone proportion. Each panel plots each gastruloid's share of the first-named clone at 120 h against its seeded share. The dashed grey line corresponds to the neutral null, where initial and final proportions are equal. Each colored curve represents fit of $\text{logit}(\text{share at 120 h}) = \alpha + \beta \cdot \text{logit}(\text{seeded share})$. Shares are clipped to 1–99%. Shaded bands represent a 95% bootstrap interval (2,000 resamples of gastruloids within each seeding). Open circles show mean ± SEM, and the filled black circle represents the predicted fixed point $x^* = \text{logistic}(\alpha / (1 - \beta))$. $\beta = 1$ is the neutral expectation, i.e., seeded proportions are kept, up to a constant growth advantage of one clone. $\beta < 1$ means the seedings converge toward $x^*$. A significant $\beta < 1$ with $x^*$ near 0% or 100% means one clone takes over. The existence of a fixed point in these maps corresponds to classification in **(A)**.

Of note, the pairing of clone 6+clone 7 has a fixed point here, but is classified as competitive as per **Methods** - fixed points >0.95 are considered “competitive.” Therefore, clone 6+clone 9, which has a fixed point at 0.91 is considered compensatory. Holm-corrected p-values are listed, which compare experimental values from the neutral null. Clone 7 + clone 9 is classified as neutral. Its mean shares converge (spread narrowing from 60 to ~30 percentage points), but the slope is not significantly below 1 ($\beta = 0.76$, $p = 0.47$), reflecting four gastruloids that contained only one clone at 120 hours. It therefore may compensate weakly.

### Extended Data Figure 7

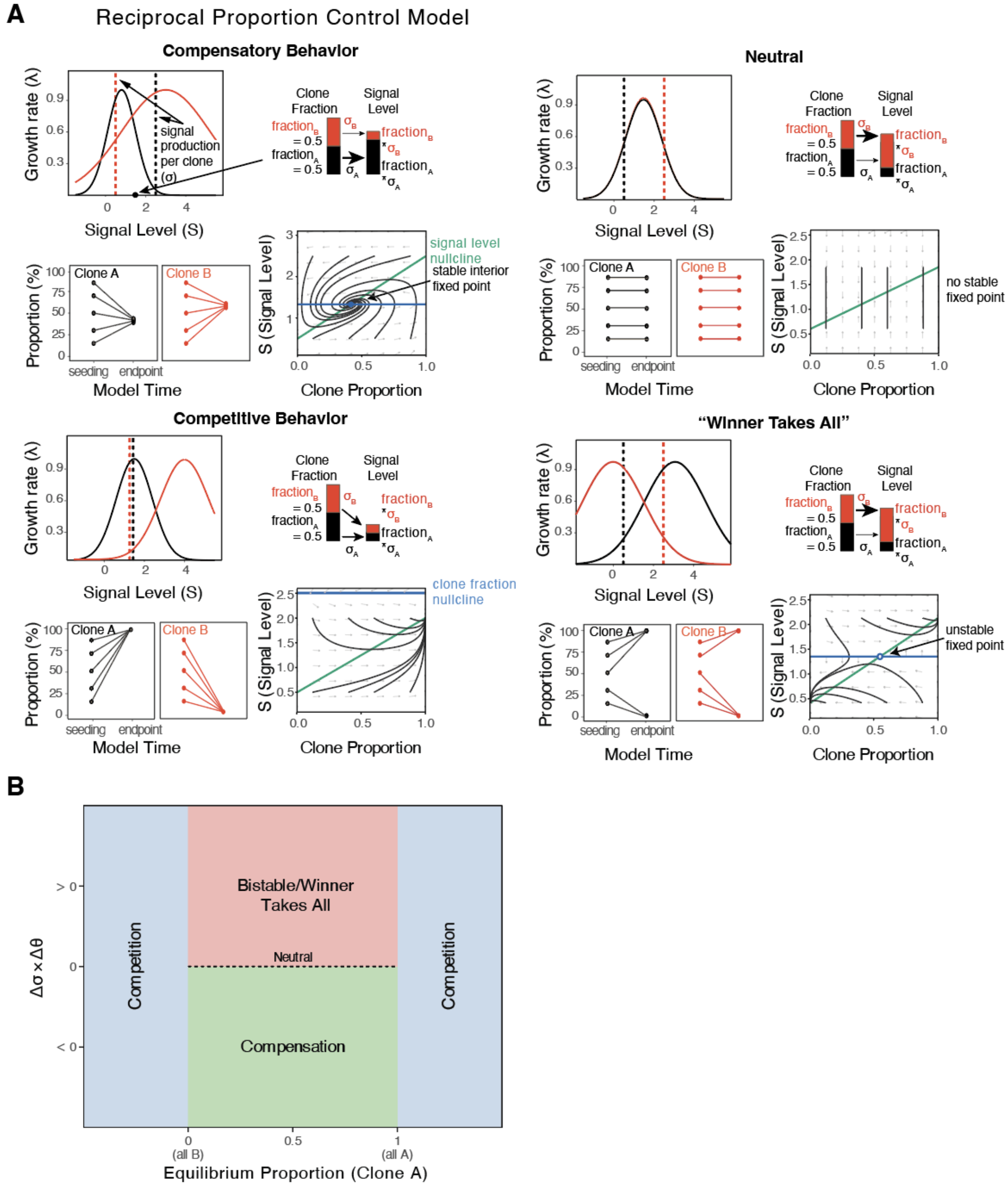


**Extended Data Figure 7. Reciprocal proportion control can produce compensatory, competitive, or neutral behavior. (A)** Simulated clone pairs demonstrating “compensatory,” “competitive”, “neutral,” or “winner takes all” behavior. Shown are signal versus growth curves for each simulated clone as well as predicted changes in each clone’s proportion over time. Also displayed are phase portraits corresponding to each simulated clone pair. **(B)** Summary demonstrating how clone pairs’ signal production ($\sigma$) and signal response ($\theta$) generate compensatory or competitive behavior. Compensatory growth behavior occurs when the clone that grows best at lower signal levels (more responsive, lower $\theta$) produces more signal (higher $\sigma$), while the clone that grows best at higher signal levels (less responsive; higher $\theta$) produces less signal (lower $\sigma$).Each clone c grows at $\lambda_c(S) = \exp[-(S - \theta_c)^2 / 2w^2]$. Both clones have the same width w and the same maximal growth rate, so they differ only in their optimum $\theta_c$ and their signal production $\sigma_c$.

### Extended Data Figure 8

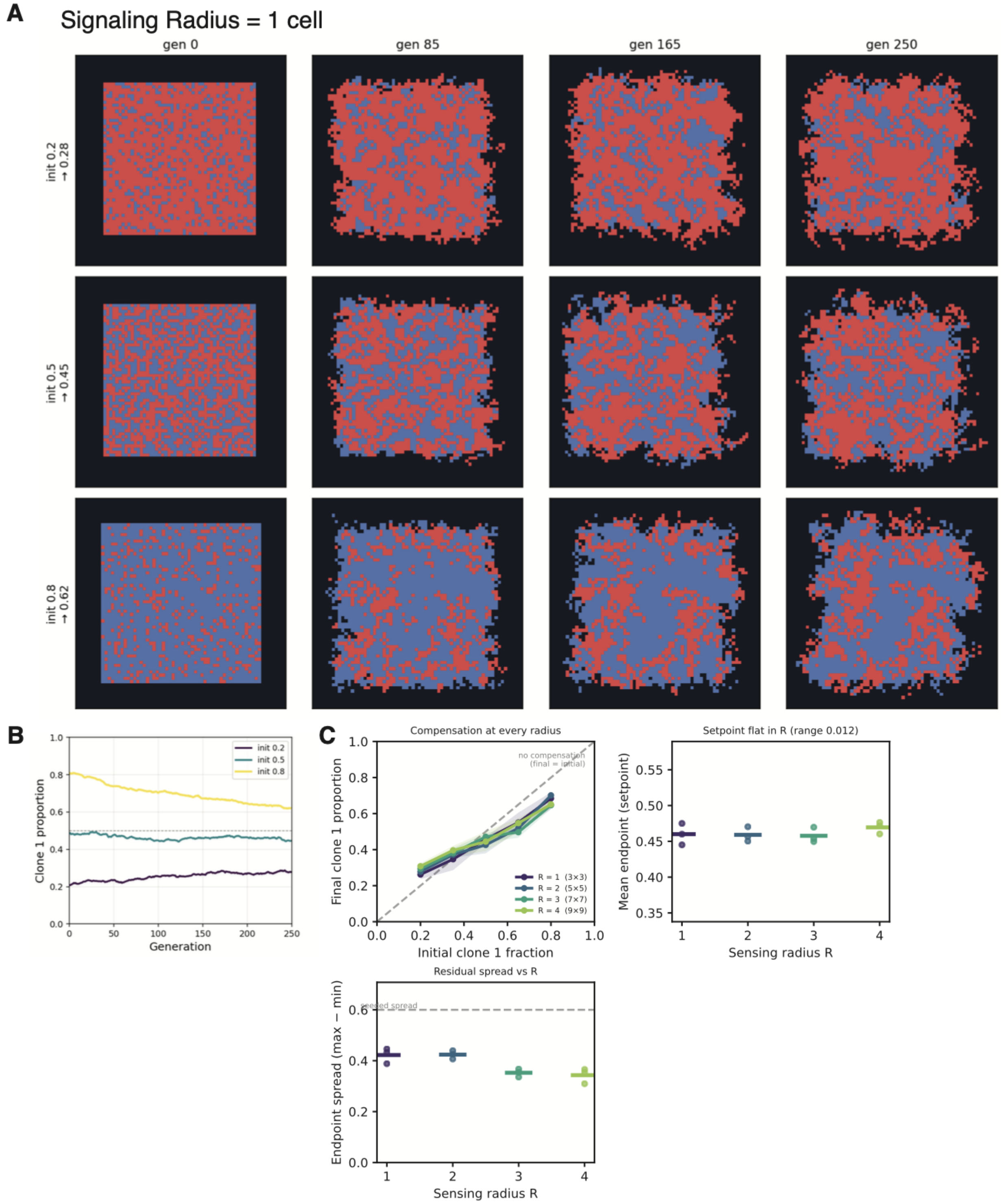

**Extended Data Figure 8. Demonstration of compensatory growth behavior produced by an agent-based implementation of the reciprocal proportion control model.** **(A)** Representative images from one simulation of an agent-based model implementation of the reciprocal proportion control model, including two clones (a red clone and a blue clone) initialized at different proportions (clone 1 proportion = 0.2, 0.5, 0.8). In this case, simulations do not assume a uniform level of signal across the entire simulated aggregate, but instead use a signaling/sensing radius of one cell. **(B)** Time course of the proportion of clone 1 (shown as red in **(A)**). **(C)** (*top left*) Comparison of final clone 1 proportions across initial fractions (0.2-0.8), for 3 replicate simulations. For comparison, the null model, where initial and final proportions have 1-to-1 correspondence is shown. (*top right*) Comparison of “target” proportions (i.e. the proportion of clone 1 upon which simulations start from different initial clone ratios converge) across different signalling radii. (*bottom left*) Comparison of the spread of final proportions among simulations starting from different initial clone ratios, across different signalling radii.

### Extended Data Figure 9

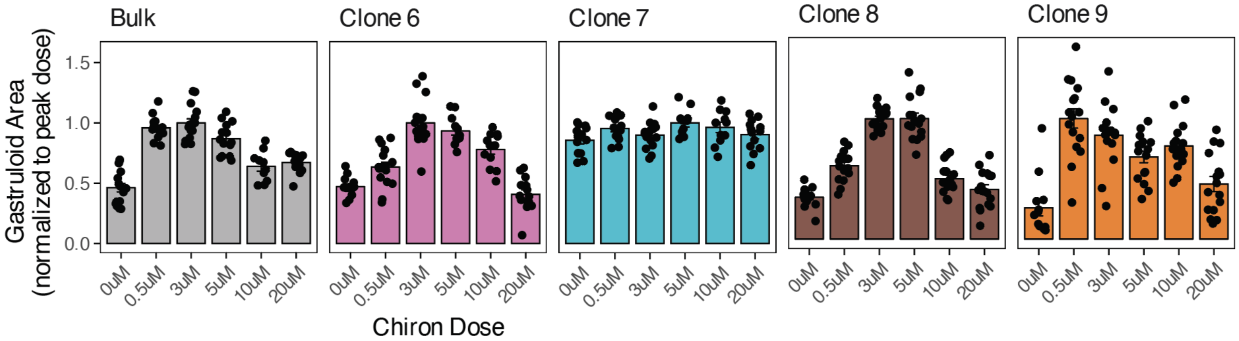


**Extended Data Figure 9. Further evidence for non-monotonic growth responses to Chiron dose in additional mES cell clones.** Chiron dose responses similar to those in **Figure 3B**. Bargraphs display gastruloid size for gastruloids made from bulk mouse embryonic stem (mES) cells or clonal mES cell lines at 120hr under different doses of Chiron. Four separately isolated clones are shown as additional evidence of heterogeneous non-monotonic dose responses to Chiron.

### Extended Data Figure 10

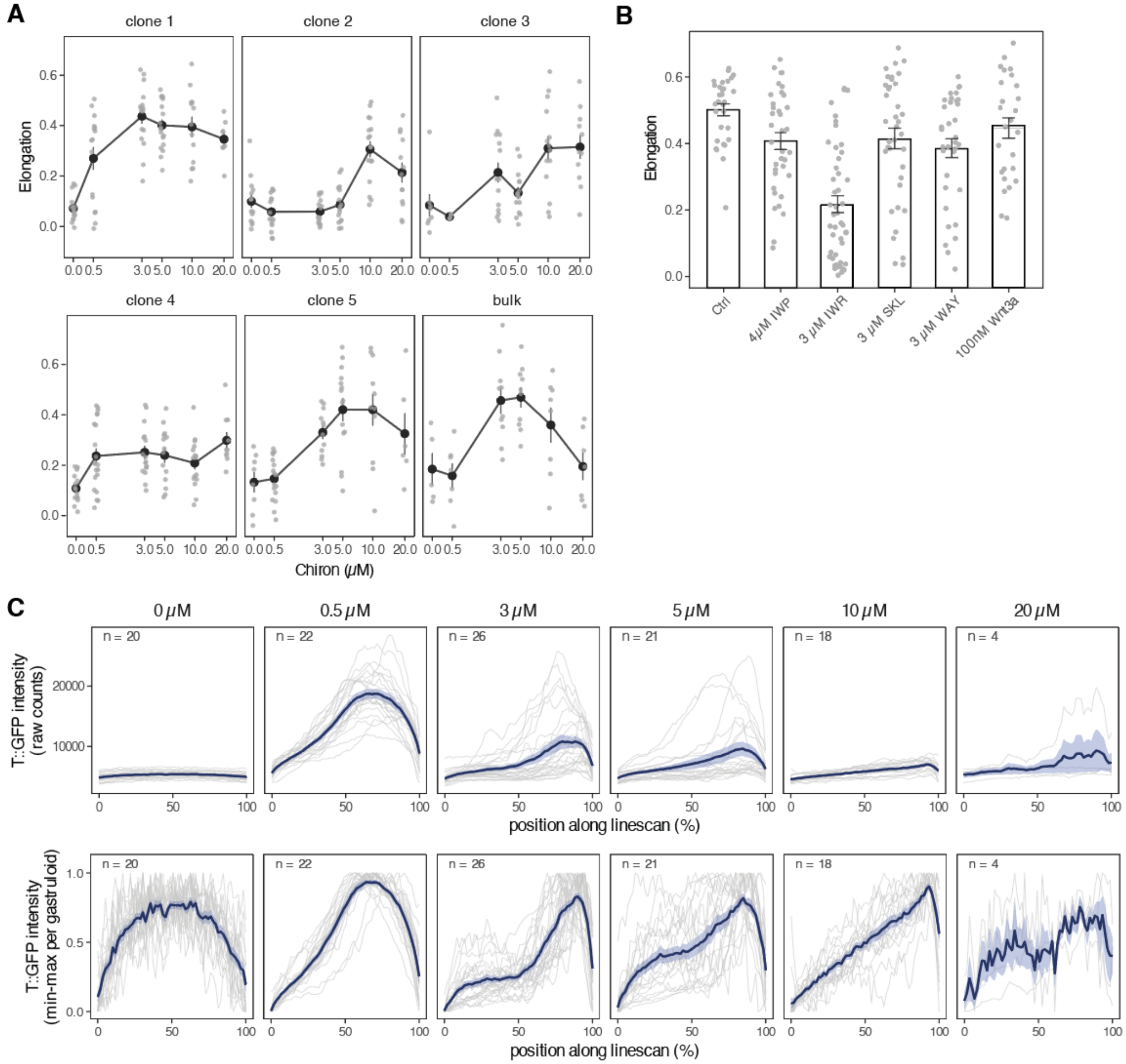



**Extended Data Figure 10. Effect of Wnt perturbation on gastruloid morphology. (A)** Line plots showing the effect of different doses of Chiron on gastruloid elongation. Each point is an individual gastruloid. Facets compare each clone and bulk gastruloids. **(B)** Elongation in gastruloids treated with activators (SKL, WAY, Wnt3a) or inhibitors (IWP, IWR) of Wnt signaling. **(C)** *(top)* Line scans showing fluorescence intensity of a GFP reporter for T in bulk gastruloids treated with various doses of Chiron showing polarization of T expression across doses but decreasing GFP intensity across doses. *(bottom)* Line scans showing min-max normalized T intensity in bulk gastruloids treated with various doses of Chiron. Data correspond to gastruloids pooled from two biological replicate experiments, and of note, gastruloids in this panel are not necessarily elongated.

### Extended Data Figure 11

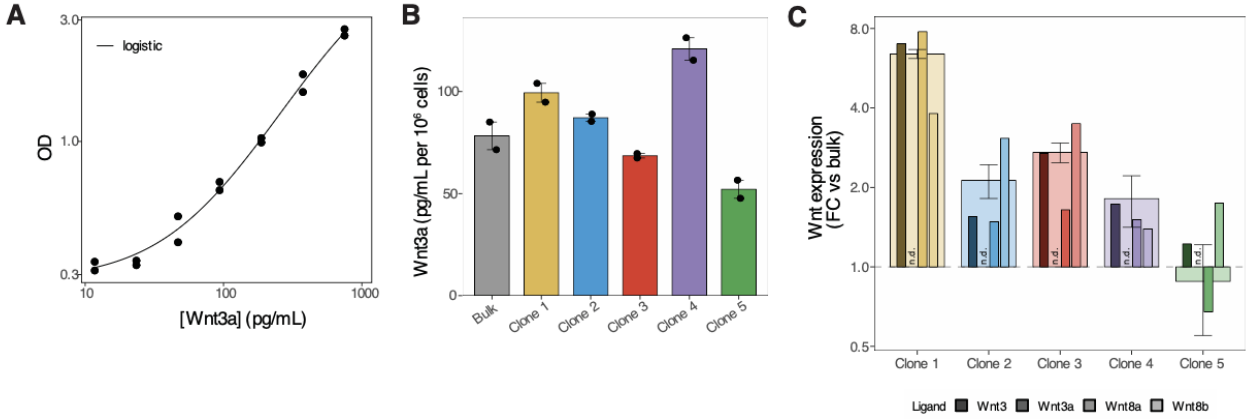



**Extended Data Figure 11. mES cell clones differ in Wnt ligand expression. (A)** Standard curve based on Wnt3a concentrations detected by a commercial ELISA kit **(B)** ELISA-measured Wnt3a in lysates prepared from each clone. **(C)** RNA-seq comparing expression of Wnt ligands across clones. Data show log2FC vs. bulk, with each narrow bar corresponding to an individual Wnt ligand. Wide transparent bars correspond to total Wnt (Wnt3+Wnt3a+Wnt8a+Wnt8b) expression. Error bars capture variation in total Wnt expression across two RNA-seq runs, each including technical replicates.

### Extended Data Figure 12

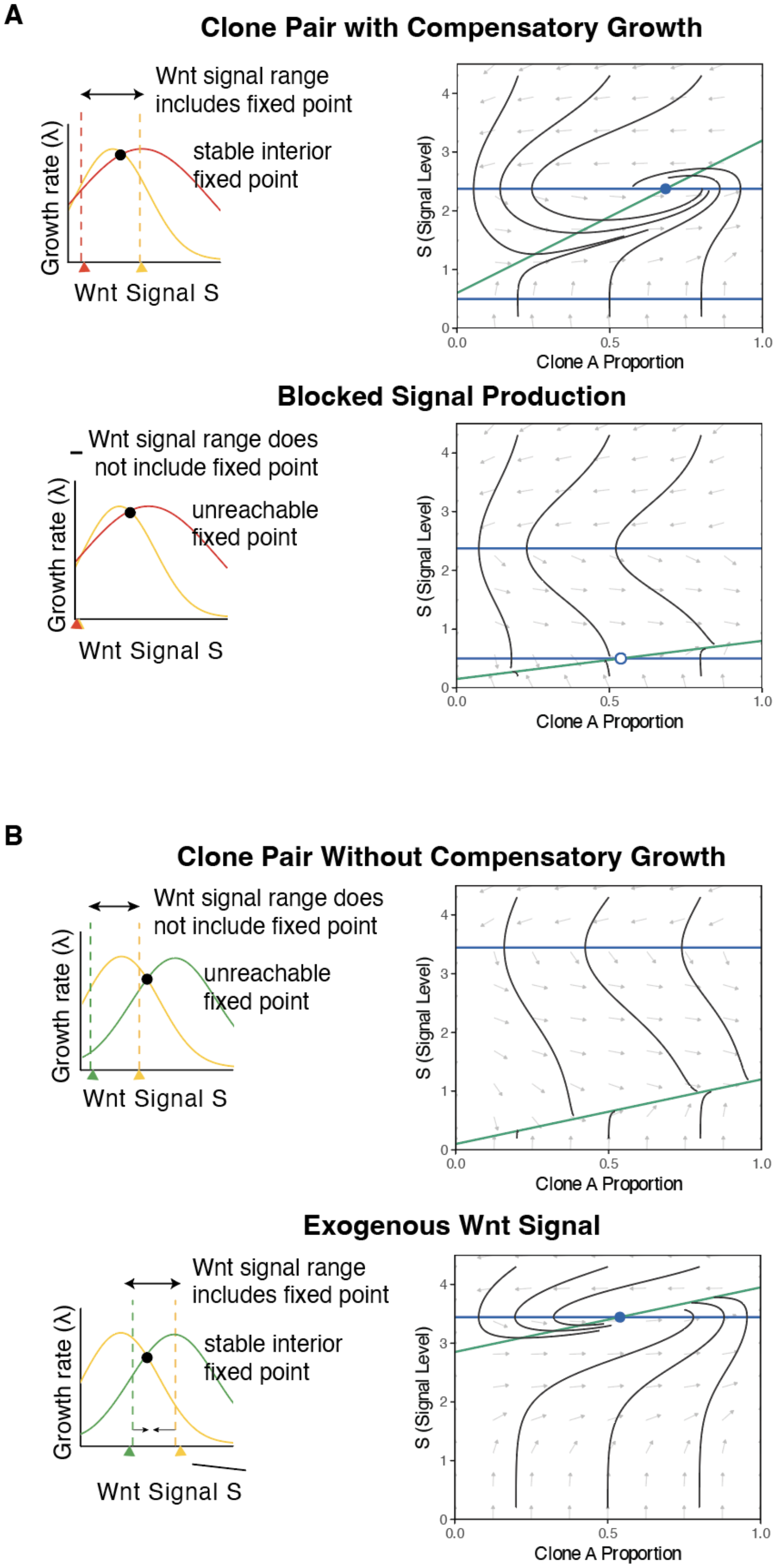

**Extended Data Figure 12. Phase portraits describing predicted behavior of clone pairs with blocked Wnt secretion or exogenous Wnt.** Phase portraits corresponding to theoretical clone pairs described in **Figure 3C** and **Figure 3E**. **(A)** (*top*) A phase portrait corresponding to a clone pair that typically compensates under control conditions. A stable fixed point is present. The blue line corresponds to the clone fraction nullcline, and the green line corresponds to the signal nullcline. (*bottom*) Phase portrait of the same clone pair when Wnt secretion is blocked. A stable fixed point is no longer present when the signal production at all clone proportions is too low. **(B)** (*top*) A phase portrait corresponding to a clone pair that typically does not compensate under control conditions. A stable fixed point is not present because the signal nullcline and clone fraction nullcline do not intersect. (*bottom*). Phase portrait of the same clone pair when exogenous Wnt is supplied. A stable fixed point is now present.

### Extended Data Figure 13

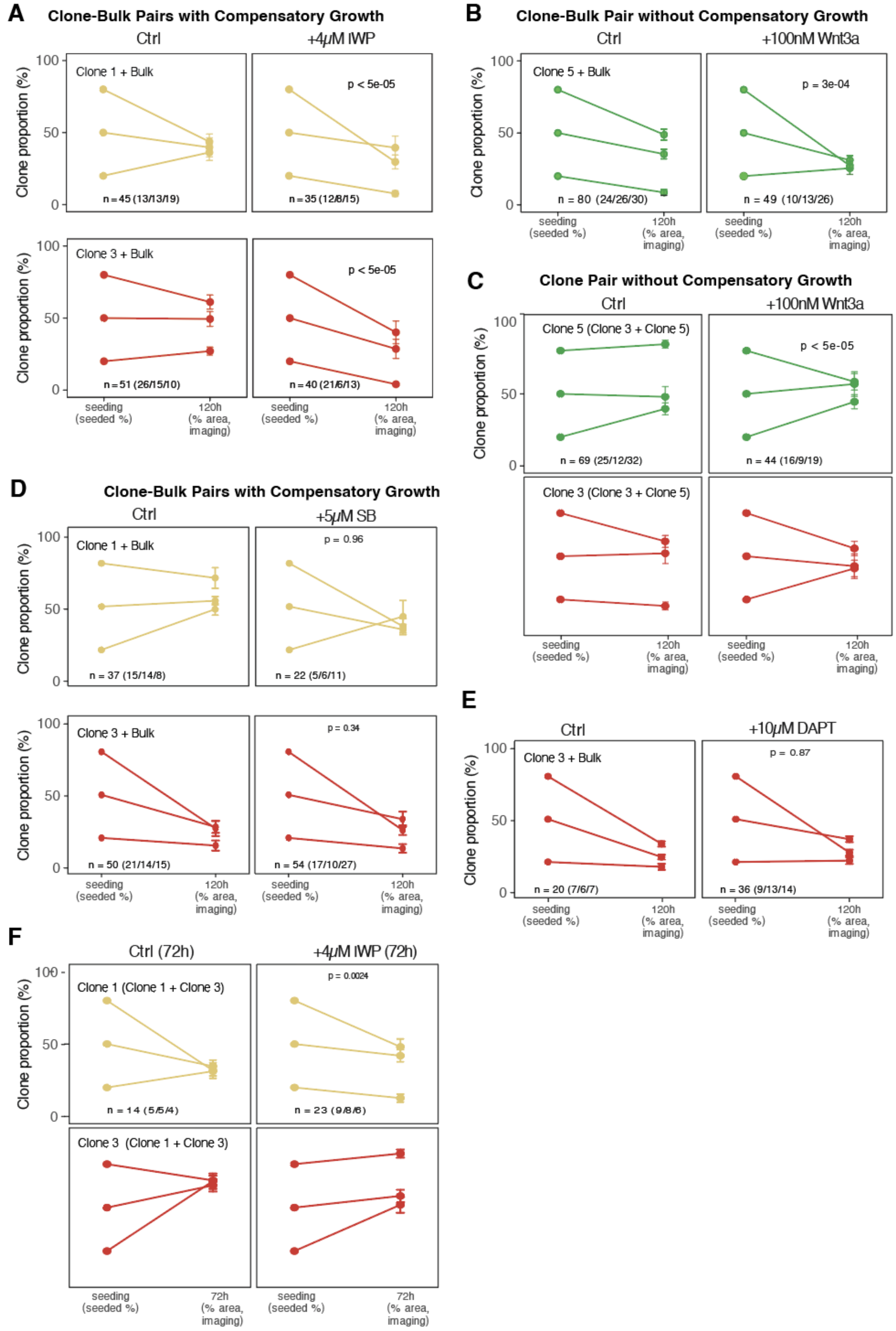

**Extended Data Figure 13. Additional examples showing the effect of perturbations to Wnt signaling on compensatory growth in chimeric gastruloids. (A)** Line plots showing changes in the proportion of gastruloid cross-sectional area occupied by a fluorescently-labeled clone (compensators) in two clone-bulk chimeras. Facets show a comparison between compensatory growth under control conditions and a lack of compensatory growth in the presence of IWP-2. **(B)** Line plots showing changes in the proportion of gastruloid cross-sectional area occupied by a fluorescently-labeled clone (poor compensator) in a third clone-bulk chimera. Facets show a comparison between absent compensatory growth under control conditions and the presence of compensatory growth under Wnt3a treatment. **(C)** Line plots showing changes in the proportion of gastruloid cross-sectional area occupied by each fluorescently-labeled clone in a clone-clone chimera that does not demonstrate compensatory growth under control conditions. Facets show a comparison between absent compensatory growth under control conditions and the presence of compensatory growth under Wnt3a treatment. **(D)** Line plots showing changes in the proportion of gastruloid cross-sectional area occupied by a fluorescently-labeled clone (compensators) in two clone-bulk chimeras. Facets show a comparison between compensatory growth both under control conditions in the presence of Nodal signaling inhibitor SB-431542. **(E)** Line plots showing changes in the proportion of gastruloid cross-sectional area occupied by a fluorescently-labeled clone (compensator) in a clone-bulk chimera. Facets show a comparison between compensatory growth both under control conditions in the presence of Notch signaling inhibitor DAPT. **(F)** Line plots showing changes in the proportion of gastruloid cross-sectional area occupied by each fluorescently-labeled clone in a clone-clone chimera that demonstrates compensatory growth under control conditions. Facets show a comparison between the presence of compensatory growth under control conditions and the absence of compensatory growth under IWP-2 treatment.

### Extended Data Figure 14

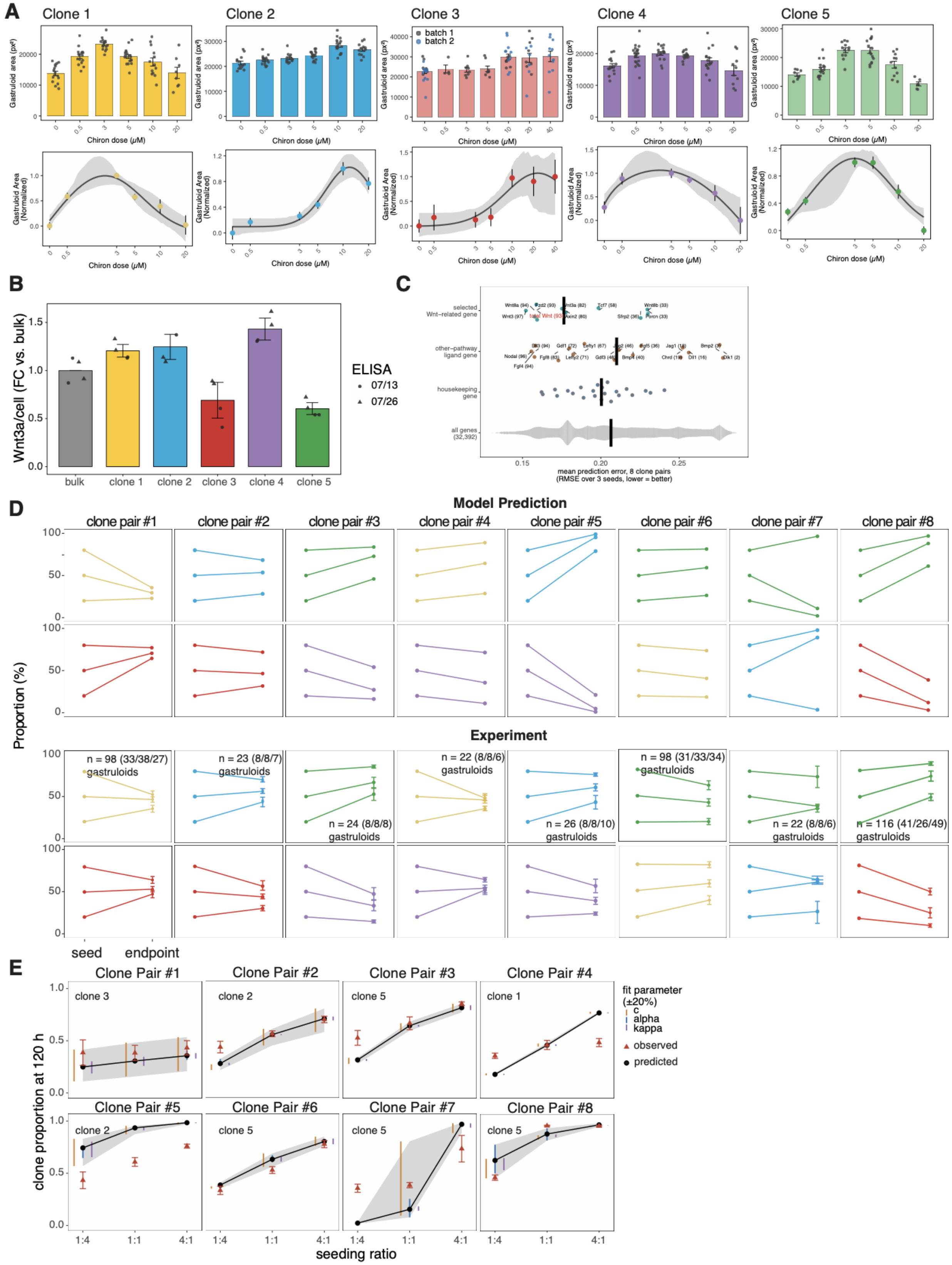

**Extended Data Figure 14. Measured parameters used for the reciprocal control model, and evaluation of model performance.** **(A)** *(top)* Bargraphs showing gastruloid size at different Chiron doses for all 5 clones. *(bottom)* bell curves and 95% bootstrap bands fitted to Chiron dose responses. **(B)** Wnt3a/cell, measured from ELISA, represented as fold change versus bulk. Data comprise two independent replicate experiments (2 technical replicates/experiment). **(C)** Comparison of the ability of different pathways to serve as the “signal” in the reciprocal control model. Shown is the mean prediction error when expression of different genes is used as the model’s “signal production” parameter. Every gene's expression across the five clones was used in place of the ELISA measurement as the model's signal production. The profile was log(CPM + 0.05), centred, and rescaled to the spread of the clones' fitted optima. All other parameters were held at their fitted values. Labels give each gene's percentile among all genes (100 = lowest error); black bars are category medians. We tested 10 Wnt ligands, including *Wnt3a*, *Wnt3*, and total Wnt (*Wnt3+Wnt3a+Wnt8a+Wnt8b*) as well as 17 other signaling ligands associated with Nodal, Notch, BMP, and FGF signaling, comparing these to a set of 23 housekeeping genes as well as all 31,392 genes. *Wnt3* (97th percentile), *Wnt8a* (94), and total Wnt (93) all scored within the top 93 percentile of genes, with *Nodal* (96), *Dll3* (94), and *Fgf4* (94) also among the top genes. Wnt-related genes had lower error than all other genes (median 0.177 vs 0.207; two-sided Wilcoxon rank-sum test, $p = 0.029$). **(D)** Model predictions *(top)* and experimental outcomes *(bottom)* for all eight clone pairings. **(E)** Sensitivity of predictions to the three fitted parameters. Shown are the proportion of the first-named clone at 120hr against seeding ratio, for each pairing. The black line shows the predicted proportions produced by the fitted model ($c = 2.80$, $\alpha = 2.353$, $\kappa = 4.706$; RMSE 0.175 across the 24 endpoints); the grey shaded region shows the range of predictions when each parameter is changed by ±20% (six perturbations); coloured ticks show the range from each parameter alone ($c$, $\alpha$, $\kappa$); red triangles show experimentally-measured proportions ± SEM.

### Extended Data Figure 15

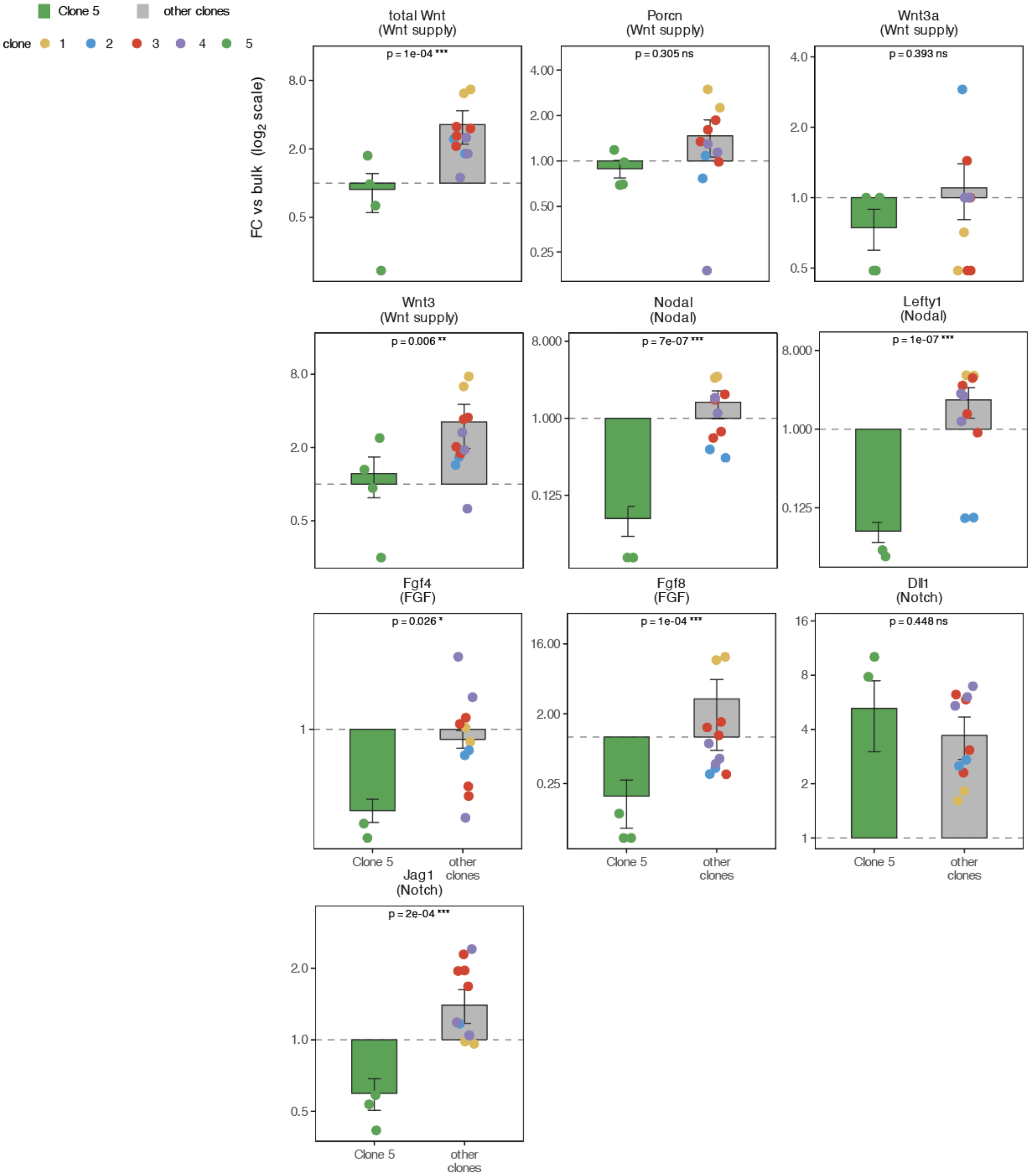



**Extended Data Figure 15. RNA-seq of mES cell clones.** RNA-seq comparing expression of signaling ligands between clone 5 (poor compensator) and other clones. P-values are reported, from a two-sided t-test.

### Extended Data Figure 16

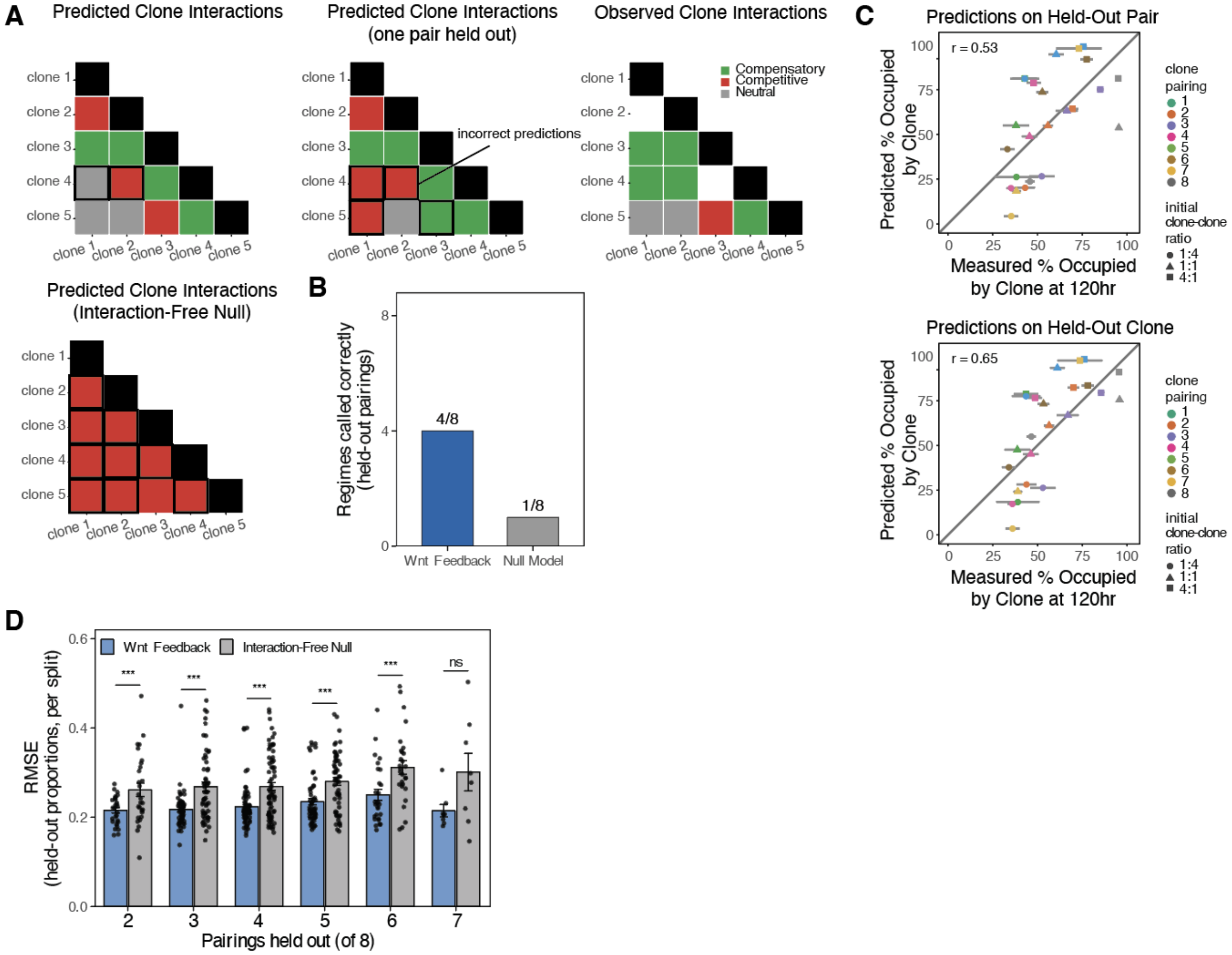



**Extended Data Figure 16. Additional validation of the reciprocal proportion control model. (A)** Predicted clone growth interaction classes when scaling parameters are fit to 7 clone pairs and used to predict the behavior of the eighth. **(B)** Comparison of the proportion of correctly-predicted growth behaviors between the reciprocal proportion control model (Wnt Feedback) with the interaction-free null. **(C)** Scatterplots comparing measured and predicted proportions of gastruloid area occupied by a clone in chimeric gastruloids. Predictions are of *(top)* a held-out pair of clones, with fitted parameters generated for the seven remaining clone pairs or *(bottom)* all pairs involving a held-out clone. **(D)** Bargraphs comparing root-mean-square error (RMSE) of predictions on held-out clone pairs, comparing the reciprocal proportion control model with the interaction-free null. *$p<0.05$ by a two-sided Wilcoxon signed-rank test.

#### Supplementary Movie 1

Visualization of the timecourse of clone proportion and signal level in simulated aggregates comprising theoretical clones A and B. Shown are aggregates initially comprised of 20% clone A and 80% clone B or 20% clone B and 80% clone A.

#### Supplementary Movie 2

Visualization of the effect of sweeping the maximum growth rate of one clone on final clone proportions in a theoretical clone combination.

#### Supplementary Movie 3

Visualization of the effect of shifting the signal versus growth curves of both clones on final clone proportions in a theoretical clone combination.

#### Supplementary Movie 4

Visualization of the effect of sweeping the separation between two simulated clones’ signal versus growth curves on final clone proportions.

#### Supplementary Movie 5

Visualization of the effect of sweeping the signal production of one clone on final clone proportions in a theoretical clone combination.

#### Supplementary Movie 6

Visualization of the effect of sweeping the width of one simulated clone’s signal versus growth curve on final clone proportions in a theoretical clone combination.

#### Supplementary Movie 7

ABM simulation demonstrating compensatory growth.
